# Evolution of Age-Related Brain Iron Accumulation: Exploring a Potential Factor in Human-Specific Vulnerability in Neurodegeneration

**DOI:** 10.64898/2026.12.11.772613

**Authors:** Anne Schmieder, Felix Büttner, Pierre-Louis Bazin, Lama Eraj, Kerrin J. Pine, Ilona Lipp, Maëlig Chauvel, EBC Consortium, Richard McElreath, Carsten Jäger, Gerald Falkenberg, Dennis Brückner, Gökberk Alagöz, Simon E. Fisher, Catherine Crockford, Roman M. Wittig, Nikolaus Weiskopf, Evgeniya Kirilina

**Author notes:** authors with equal contributions (Anne Schmieder, Felix Büttner). www.eva.mpg.de/ecology/projects-and-research-groups/evolution-of-brain-connectivity/ (EBC Consortium). **Author Contributions:** Conceptualization: EK, NW; Methodology: AS, PB, KP, MC, RM, GF, DB, FB, EK, NW, CC, RMW, MM, CJ, LE, GA, SEF; Software: PB, KP, AS, FB, IL, RM; Validation: AS, FB; Formal analysis: AS, FB, EK, DB, PB, LE; Investigation: AS, FB, EK, CJ, MC, LE; Resources: NW, CC, RMW; Data Curation: AS, FB, LE; Writing - Original Draft Writing: AS, FB, EK; Review & Editing: everybody, Visualization: AS, FB, EK, PB; Supervision: EK, NW; Project administration: AS, FB, EK; Funding acquisition: NW, CC, RMW.

## Abstract

No other species, including non-human great apes, suffers from neurodegeneration and related cognitive decline to the extent seen in humans. There is increasing evidence that this is not solely due to our longer lifespan but that additional factors render the human brain more vulnerable to degeneration. A major risk factor for human neurodegenerative diseases including most prevalent Alzheimer’s and Parkinson’s diseases is “brain rusting” – the age-related accumulation of iron promoting oxidative stress. Subcortical regions accumulate disproportionately high levels of iron in humans, making them particularly vulnerable. It has not previously been studied whether increased subcortical iron accumulation is a feature of the large, metabolically active human brain or is shared with other hominids. To answer this question, we compared the regional patterns and lifespan dynamics of subcortical iron accumulation in humans and chimpanzees combining ultra-high-field quantitative MRI with X-ray fluorescence microscopy in ethically sourced post mortem chimpanzee brains. We observed human-like inter-regional distribution of subcortical iron in our closest living relatives, differing from more distantly related primates. However, iron accumulation rates differed significantly between humans and chimpanzees: in humans, iron levels increased more rapidly with age, resulting in higher concentrations earlier in adulthood. Sex-specific analysis revealed a strong difference between species: female chimpanzees showed higher iron levels than males, a difference not detected in humans. These findings suggest that accelerated subcortical iron accumulation may be an evolutionarily recent feature of human brain aging and that the human brain may experience greater lifetime exposure to iron-mediated oxidative stress, potentially increasing its vulnerability to neurodegeneration.

**Significance Statement:** We found significant differences in age-related brain iron accumulation between chimpanzees and humans, revealing faster iron accumulation in humans. Evolutionary functional and anatomical remodeling of the subcortex is accompanied by changes in iron accumulation, as observed in the red nucleus. Our findings may indicate that the human brain is exposed to elevated iron levels earlier in life than in chimpanzees, potentially increasing oxidative stress and the risk of neurodegeneration as iron overload constitutes a major risk factor for the development of neurodegenerative disorders. Moreover, large sex differences in brain iron observed in chimpanzees were not present in humans. These results may contribute to understanding the human-specific vulnerability to neurodegenerative diseases and sex differences in brain aging.

## Introduction

Maintaining a large and complex brain across an extended lifespan represents a key constraint on human longevity. Neurodegeneration and age-related cognitive decline constitute major causes of disability in aging populations and affect humans to a degree not observed in other species (1–3). Understanding why the human brain appears particularly vulnerable to degeneration is therefore a central question in neuroscience. Comparative studies of brain aging are needed to identify the biological features that distinguish human brains from that of other species (4). Hallmarks of human brain aging include cortical atrophy and the accumulation of misfolded proteins associated with neurodegenerative disorders such as Alzheimer’s and Parkinson’s diseases, which are frequently accompanied by progressive cognitive decline (5, 6). Although some aspects of human vulnerability have been attributed to our extended lifespan, there is increasing evidence that human brain aging differs qualitatively from that of other primates, including our closest relatives among the great apes (3, 4). For example, humans exhibit more pronounced tau pathology and distinct patterns of cortical atrophy in age compared to non-human primates (1, 7, 8). This suggests that other biological factors besides a long lifespan contribute to the human brain’s increased susceptibility to age-related degeneration.

A prominent feature of human brain aging is the progressive accumulation of iron (9–15). While iron is an essential trace element required for processes such as energy supply, oxygen transport, and neurotransmitter synthesis, excess iron can promote oxidative stress through the formation of reactive oxygen species (9, 16–19). Elevated brain iron has been implicated in the pathogenesis of several neurodegenerative diseases (20–22), including Parkinson’s disease (5), Alzheimer’s disease (6), multiple sclerosis (23–25) and Huntington’s disease (19, 22, 26). Subcortical regions accumulate particularly high levels of iron and are exposed to elevated iron concentrations early in life, which may contribute to their vulnerability to neurodegeneration (10, 11, 27–30). A seminal cross-sectional study by Hallgren and Sourander (11) reported the highest iron levels in subcortical structures and described their age-related accumulation using an exponential saturation function with characteristic time constants of approximately 10 to 20 years. Importantly, subcortical regions differ not only in their total iron levels but also in their rates of accumulation, with the globus pallidus (GP), red nucleus (RN), and substantia nigra (SN) reaching high iron levels earlier in life than other iron-rich regions such as the putamen (PUT, (11)).

This early histological finding has been recently confirmed by quantitative magnetic resonance imaging (qMRI) (15, 31, 32), and quantitative susceptibility mapping (QSM) (33, 34), which provide new opportunities to non-invasively quantify iron levels across the whole brain, across different regions and age groups even in longitudinal analyses (32, 35–37). Combined with automated methods for subcortical segmentations, qMRI offers an efficient way to study large cohorts (35), healthy and pathological aging and perform inter-species comparisons.

While other aspects of brain aging - such as cortical thinning and the development of amyloid and tau pathology - have been compared across species, quantitative cross-species analyses of brain iron accumulation remain scarce (1, 3, 38, 39). It is unclear if increased iron accumulation in the human brain is a specific feature of our large and metabolically active brain, or if this is a trait that we share with other species. Commonly used laboratory animals, such as rodents or ferrets, are not suitable for answering these questions or to serve as appropriate models. Their short lifespans and developmental milestones differ significantly from humans, and their brain iron levels resemble those of a newborn or toddler human (40–42). Studies on great apes can address these questions much better, since the brain size and anatomy, as well as the lifespan length, are much more comparable to humans (43, 44).

In this study, we systematically compared the age-related iron accumulation in subcortical brain structures of humans and chimpanzees. Using iron-sensitive qMRI and X-ray fluorescence imaging (µXRF) in ethically-collected post mortem chimpanzee brains and previously published human data, we examined differences in the spatial and temporal patterns of iron accumulation between the two species. Faster iron accumulation in the brains of humans compared to chimpanzees was found as a unique feature of human brain aging. Chimpanzees showed sex-specific differences not observed in humans.

## Results

### Mapping subcortical iron in chimpanzee brains using quantitative MRI and X-ray fluorescence

To quantify the age related iron accumulation in the chimpanzee subcortex, we analyzed 22 post mortem formalin-fixed chimpanzee brains with ages covering the entire chimpanzee lifespan (ages from 1 m to 56 y, 8 females, 14 males, Supplementary Table 1) ethically sourced within the Evolution of Brain Connectivity (EBC) project (45, 46). Ultra-high resolution (300 µm) ultra-high field (7 T) MRI using multiparametric mapping (47, 48), provided quantitative maps of iron- and myelin-sensitive parameters including the effective transverse relaxation rate (R2*) (49). We quantified subcortical iron using quantitative R2*, as this has been shown to be linearly related to tissue iron concentration (50, 51). We validated and calibrated R2*-based iron estimates by quantitative iron mapping using µXRF in a subset of five animals with different ages (1 m, 1 y 9 m, 16 y, 30 y, 44 y). Representative R2* maps and quantitative µXRF iron maps for two individuals (male, 16 y; female, 44 y) are shown in Fig. 1, all iron maps are shown in Supplementary Fig. 1.

**Figure 1:**
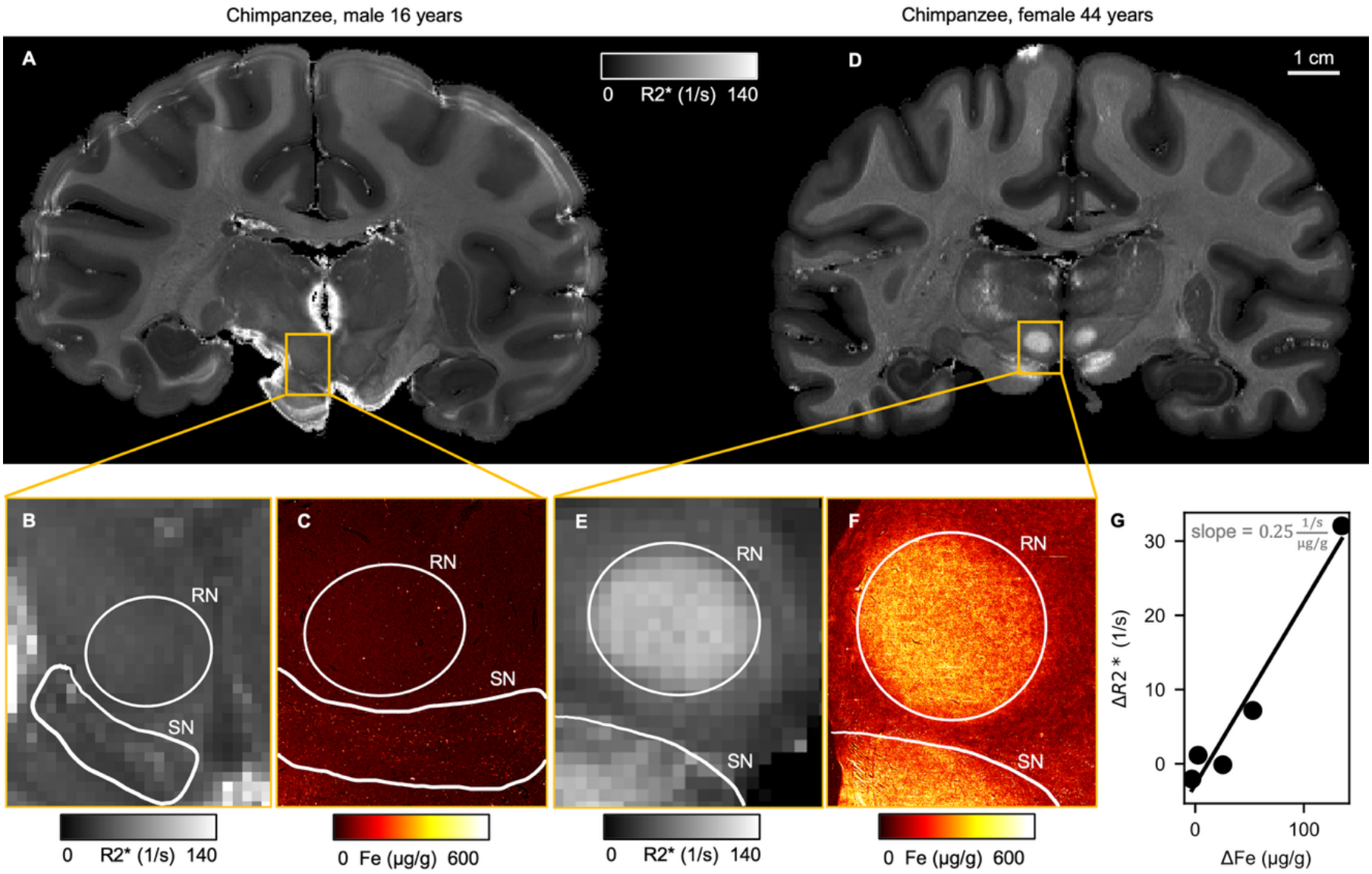
Brain iron quantification using quantitative R2* MRI maps and element mapping by X-ray fluorescence. **A&D:** Quantitative R2* in a coronal slice of the 16-year-old adolescent and 44-year-old adult chimpanzee. **B&E:** Zoom-in region including red nucleus (RN) and substantia nigra (SN). **C&F:** Quantitative iron map from a similar section. In the adult, high-R2* regions like RN and SN correspond to areas with increased iron concentration. **G:** The orthogonal distance regression validated the linear dependency of R2* and the iron concentration in RN (Pearson r = 0.98, p = 0.0045). For both metrics we subtracted means of the surrounding tissue.

The mean iron concentration in the RN (also termed the nucleus ruber) measured using µXRF in the two adult chimpanzees, 156±52 µg/g (30 y) and 291±89 µg/g (44 y), fell well within the range of concentrations reported for the RN in adult human brains, with a population mean of 198±69 µg/g (mean iron ± standard deviation in RN, > 30y) (11). This provides histological evidence for comparable levels of iron in adult chimpanzee and human brains (Table 1). Visually, there was a good correspondence between the R2* maps and the quantitative µXRF iron maps in chimpanzee brains. Regions with increased iron concentration in the quantitative iron maps from µXRF (like RN and SN) corresponded to areas with high R2* (Fig. 1E&F). The quantitative comparison revealed a strong correlation between mean regional R2* and mean regional iron concentrations in the RN across five animals with different ages supporting the use of R2* as a quantitative marker for brain iron (Fig. 1G, Pearson correlation coefficient 0.98, p = 0.0045). The slope of the linear dependence between R2* and mean iron values obtained using an orthogonal distance regression (ODR) was 0.25 ±0.03 1/s 1/(µg iron/g wet tissue weight (wtw)). This value is in a very good agreement with previous reports in post mortem human cortical gray matter, 0.263±0.06 1/s 1/(µg iron/g wtw)^1^). Based on these qualitative and quantitative validation, R2* was used as a quantitative biomarker of tissue iron content across the lifespan.

**Table 1:** Mean iron concentrations and mean R2* and mean MTsat in the red nucleus (RN) and surrounding tissue, determined using qMRI and µXRF in five post mortem chimpanzee brains. The mean iron concentration in the human RN was computed in the set of ≥ 30-year-old adults in Hallgren and Sourander.

| Age, sex | Iron concentration (mean ± SD, µg/g(wtw) |  | R2* (mean ± SD,1/s) |  | MTsat, (mean ± SD, p.u.) |  |
|  | RN | Surrounding | RN | Surrounding | RN | Surrounding |
|---|---|---|---|---|---|---|
| 0.1 y, male | 59±23 | 61±23 | 14±3 | 16±5 | 3.7±0.6 | 3.8±0.7 |
| 1.7y, male | 84±22 | 58±19 | 27±2 | 27±5 | 5.2±0.5 | 5.3±1.0 |
| 16 y, male | 68±23 | 65±23 | 43±6 | 41±12 | 7.3±1.0 | 6.7±1.0 |
| 30 y, male | 156±52 | 103±32 | 48±22 | 41±9 | 6.9±1.4 | 6.4±1.1 |
| 44 y, female | 291±89 | 156±56 | 79±24 | 47±7 | 7.8±0.9 | 8.0±1.2 |
| chimpanzee<br>(≥30 y) | 224±64 |  |  |  |  |  |
| human<br>(≥30 y) | 194±68 |  |  |  |  |  |

### Comparison of subcortical iron load between chimpanzees and humans

Median R2* in subcortical regions in the set of 22 post mortem chimpanzee brains were compared to median R2* in 38 in vivo human brains (26 - 57 y, mean age ± SD: female 42.8±9.8 y; male 41.0±8.6 y) (35). The human subjects were selected from the openly available 7T AHEAD dataset by choosing a subset of participants, age–matched to the chimpanzee cohort using a Z-Score filtering approach. The subcortical regions were segmented using the multi-contrast anatomical subcortical structure parcellation (MASSP) algorithm in both species (52, 53). MASSP jointly uses multiple quantitative multiparametric maps jointly (Fig. 2). The segmentation algorithm was adapted to formalin-fixed chimpanzee brains by adjusting geometrical priors and priors for quantitative tissue values. We selected a subset of eight subcortical regions based on size, functional significance and robustness of segmentation (15): the subthalamic nucleus (STN), SN, RN, globus pallidus pars interna (GPI), globus pallidus pars externa (GPE), thalamus (THA), amygdala (AMG), and striatum (STR). The segmentations in chimpanzees were corrected manually in case of tissue damage, cuts and strong deformations in some post mortem specimens and some regions (i.e. for SN and RN).

**Figure 2:**
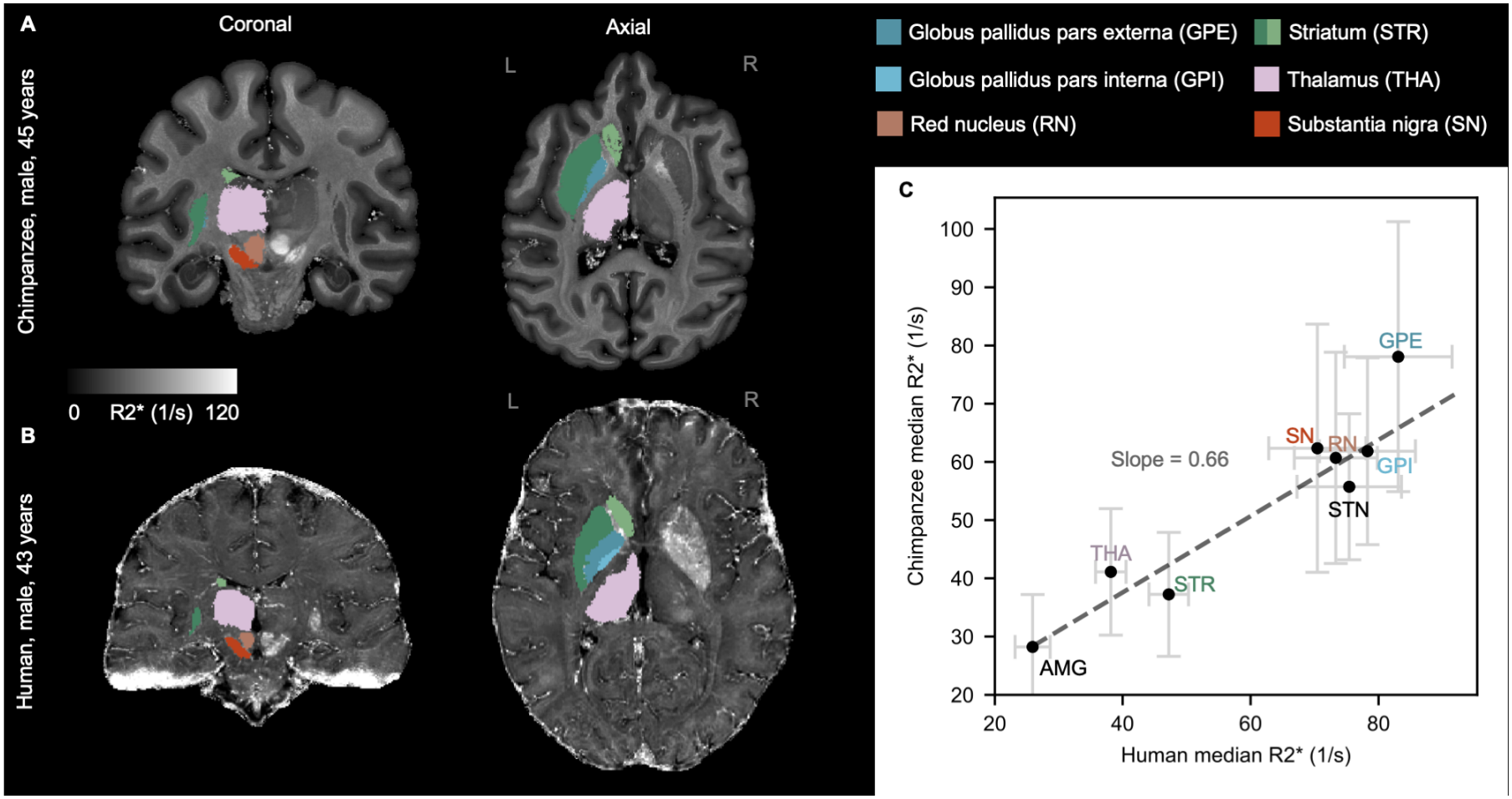
Universal law of iron level scaling across subcortical regions in adult humans and chimpanzees. **A:** Quantitative R2* map of a chimpanzee (sample #Q, 45 years) overlaid with the subcortical segmentation on the left hemisphere (MASSP adapted for non-human primates). Median R2* of striatum is measured in the segmented region of putamen and caudate nucleus. **B:** Quantitative R2* map of a human (male, 43 years) from the AHEAD dataset with its MASSP segmentation. Color coding for selected regions is shown. In the initial MASSP segmentation, putamen and caudate nucleus were segmented together as striatum. **C:** Median R2* in subcortical regions of chimpanzee brains plotted against the corresponding human values showed a linear relationship (error bars representing the standard deviation). As R2* values reflect tissue iron levels, this showed a high inter-species correspondence of the pattern of iron levels across subcortical regions (Pearson correlation coefficient = 0.94, p = 0.0005).

First, we compared iron levels across subcortical regions between adult chimpanzees and humans using median R2* in MASSP segmented subcortical regions. The pattern of iron distribution in subcortical regions was very similar in adult chimpanzee and human brains (Fig. 2C). The high correspondence is also reflected in the linear relationship between median regional R2* values in both species (orthogonal distance regression with a slope of 0.66 and an intercept of 11 1/s, Pearson correlation coefficient = 0.94, p = 0.0005, Fig. 2C). The GPE exhibits the highest iron levels in both species. The GPI, SN, RN and STN also showed high iron levels followed by THA and STR. The region with the lowest iron content of the analyzed subcortical regions in both species was the AMG. While GP and SN have previously been observed to accumulate high levels of iron in many non-human mammals^2^ (54), including other primates, iron accumulation in the RN has only been reported in humans so far. Our findings thus demonstrate that humans and chimpanzees show similar patterns of relative iron distribution between subcortical regions and that these patterns are distinct from those of evolutionarily more distant species.

### Slower brain iron accumulation in chimpanzees as compared to humans

Next, we compared the lifespan dynamics of iron accumulation in the subcortex between chimpanzees and humans, using mean R2* in chimpanzees and mean iron concentrations reported for 98 post mortem brains (0 to 96 years) by Hallgren and Sourander (11). The broad age range covered by this histological human dataset enables the modelling of lifespan trajectories of brain iron accumulation, which is not possible with currently available qMRI datasets, such as the AHEAD dataset, as they do not include individuals under 18 years of age. Among the investigated structures, three subcortical regions (GP, PUT and THA) were included in the human study (11), allowing for a direct comparison between two species (Fig. 3). For this, the data from Hallgren and Sourander’s study (Fig. 2, 3, and 8 in (11)) were digitized. The age dependence of tissue iron concentration (*Fe*) in humans and median *R2\** in chimpanzees was modeled by an exponential saturation in a Bayesian approach:

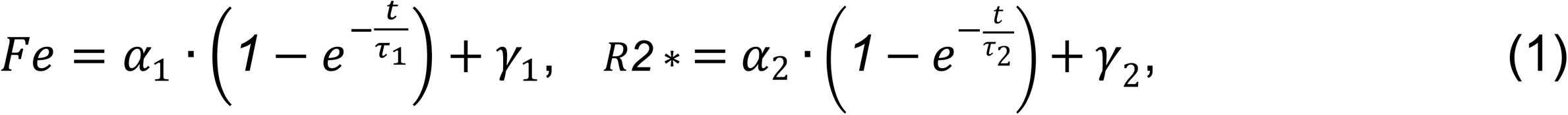

**Figure 3:**
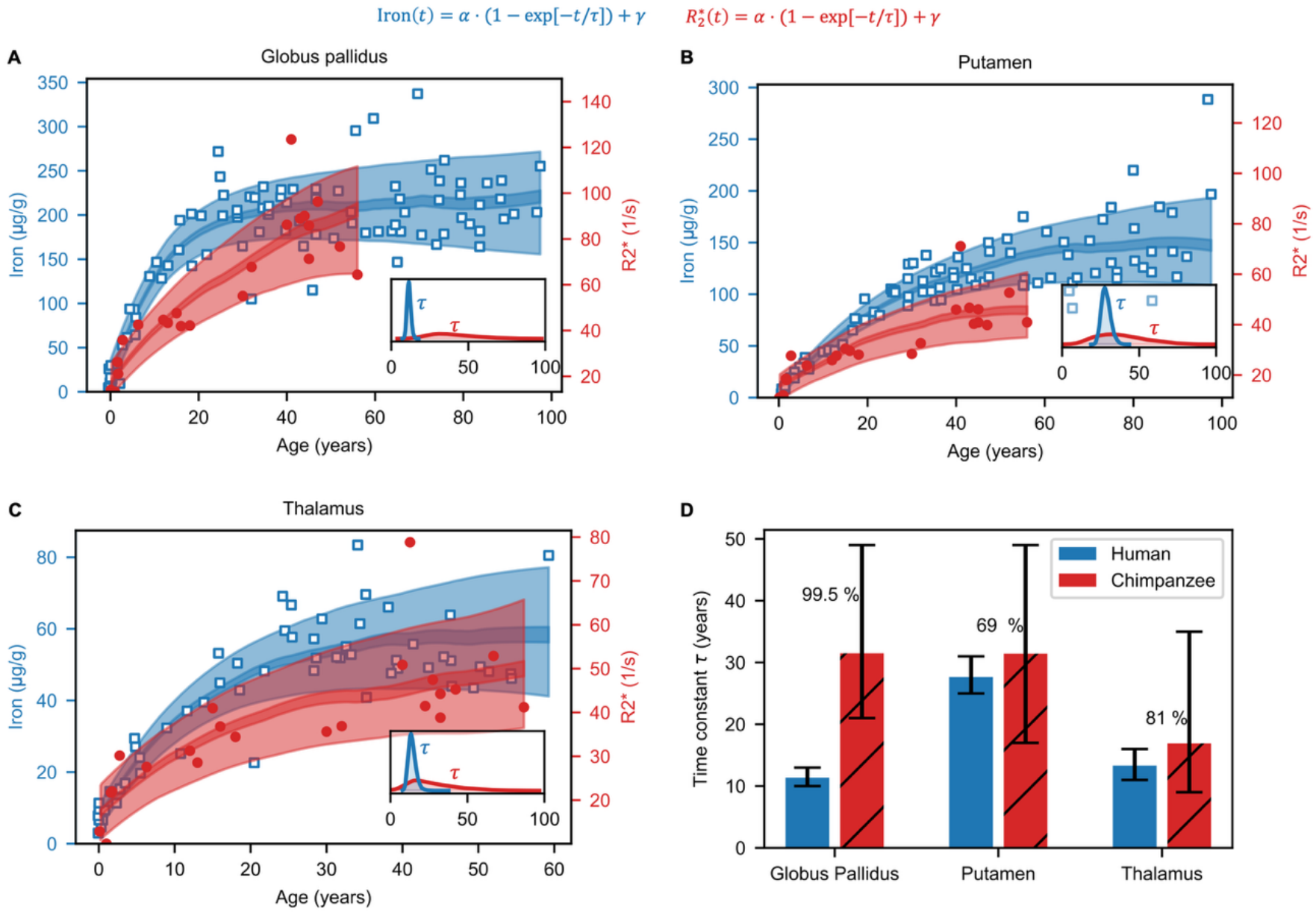
Faster iron accumulation and earlier exposure to high iron levels in the human brain. **A–C.** Age-dependence of subcortical iron levels in chimpanzees (red dots), measured with qMRI (mean regional R2* values), compared to mean iron concentrations in humans (blue dots), measured using chemical assays across different subcortical regions as reported in (11). Results of Bayesian modeling using an exponential saturation model reveal larger time constants for iron accumulation in the globus pallidus (GP), putamen (PUT), and thalamus (THA) in chimpanzees than humans. 10% and 68% highest-density intervals (HDI) confidence intervals are shown in both species as shaded areas. The insert shows the posterior distributions of the time constants in the exponential saturation model for both species. **D.** The time constant in each region showed substantially faster iron accumulation in human brains, with the largest difference in GP. Error bars denote the 68% HDI from Bayesian analysis. The percentage difference denotes the posterior contrast.

Where *t* is the age in years, *γ_i_* is the iron level (or R2*) at birth, *α_i_* is the overall change across the lifespan and *τ_i_* represents the characteristic time constant of iron accumulation or R2*. The aim was to model the lifespan iron accumulation in human (11) and chimpanzee brains and compare the time constants *τ_i_*. While the absolute values of the parameters *α_i_* and *γ_i_* cannot be readily compared between histology and qMRI measures, the time constants are directly comparable since they are a scale invariant parameters in the exponential saturation (Fig. 3). We used flat priors for *α_i_* and *γ_i_* and a truncated normal distribution based on prior histological findings in humans for the time constants (11). In chimpanzees, maximum posterior estimates for the time constant of GP was 31 years (68% highest density interval (HDI): 21 - 49 years, Bayes factor (BF) = 1.6), for PUT 31 years (HDI: 17 - 49 years, BF = 1.4) and for THA 17 years (HDI: 9 - 35 years, BF = 1.5, Supplementary Fig. 2,3,4,5,6). For the inter-species comparison, the contrast of the posterior distributions for each region was calculated by subtracting the human posterior distribution of *τ* from the chimpanzee one (55). For the GP, the results were 99.5% positive, indicating that the time constant for chimpanzees, 31 years, is greater than that for humans, 11 years. Similarly, for the PUT and THA, the results support the hypothesis that the time constants in chimpanzees are larger than those of humans (Fig. 3D). While the differences in time constants are small in the PUT and THA (four years), the GP shows a striking interspecies difference of 20 years. The consistent pattern of shorter time constants in humans across all regions suggests that iron accumulates more rapidly in the human brain than in the chimpanzee brain. This implies that human brains reach higher iron concentrations earlier in life. Consequently, the total lifetime exposure to iron in human brains may be greater, potentially contributing to an increased vulnerability to iron-associated toxicity and a higher risk of neurodegenerative diseases.

### Sex differences within and between species

Notable sex differences in subcortical R2* indicating different iron levels were observed in the brains of adult male and female chimpanzees but not in the brains of adult humans (≥18 years, Fig. 4). In chimpanzees, the females exhibited significantly higher R2* values in six out of eight subcortical regions (GPE, GPI, RN, STN, STR, THA), with the GPE and RN displaying the largest differences and highest iron levels (Bonferroni-Holm corrected ANOVA using age-matched adult chimpanzee and human subsets, Supplementary Description 1 and Supplementary Table 2&3 (35)). The average difference between females and males across the eight regions was 20.4%. The sex-related difference in chimpanzees may contribute to the large standard deviation of mean regional iron concentrations in this species (Fig. 2C).

**Figure 4:**
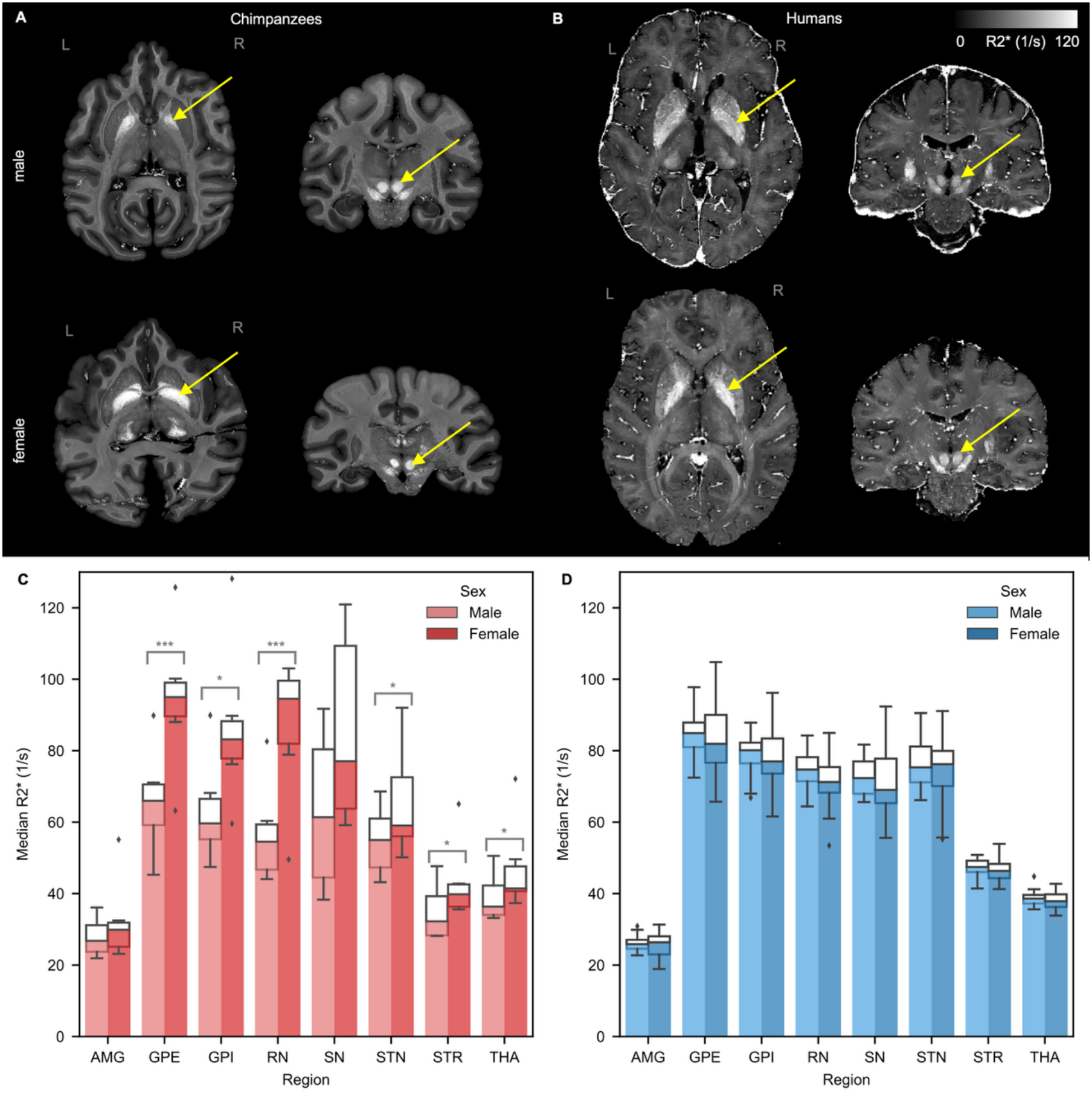
Sex differences in subcortical iron levels in chimpanzees and humans. **A:** Representative R2* maps of male (sample #Q, 45 years) and female (sample #S, 44 years) chimpanzees and **B:** male (45 years) and female (44 years) humans (107), with arrows indicating subcortical regions with highest R2* like GP and RN. Higher R2* values visible in the female chimpanzee brain, indicate higher levels of subcortical iron. **C:** Bar- and boxplots showing sex differences in subcortical brain regions of chimpanzees and **D:** humans (dark colors for females, pale colors for males). Significantly higher R2* values (up to 30%) were observed in female chimpanzees in the GPE, GPI, RN, STN, STR and THA indicating higher levels of iron (*Bonferroni-Holm-corrected significant differences of ANOVA, * *α* < 0.05, ** *α* < 0.01, *** *α* < 0.001, Supplementary Table 3). No significant differences were observed in humans, with a trend toward slightly lower values (∼2%) in females. Boxes represent IQR and whiskers show data range within 1.5 IQR, data points beyond this range are shown as diamonds.

In contrast to chimpanzees, humans did not show significant sex-related differences in subcortical iron levels. Quantitative R2* in subcortex was similar between male and female human brains, with only slightly lower R2* for females for most of the regions examined (Fig. 4B). For the six significant regions in chimpanzees (GPE, GPI, RN, STN, STR, THA), a post hoc joint ANOVA including both species showed a significant interaction between sex and species (Supplementary Table 4). This points towards larger sex differences in chimpanzees than in humans.

## Discussion

This study provides an unprecedented systematic comparison of the spatial and temporal patterns of the age-related subcortical iron accumulation – a key contributor to brain aging – in humans and our closest living relatives, chimpanzees (10, 15, 56, 57). This comparison was enabled by ultra-high-resolution, ultra-high-field qMRI applied to a unique, ethically acquired collection of primate brains (45). Combining qMRI with µXRF (Fig. 1) (58), automated subcortical segmentation (MASSP (53), Fig. 2), and Bayesian modeling, we established a comprehensive framework for examining evolutionary differences in brain aging.

We identified both evolutionary conserved and divergent features of brain iron accumulation. The inter-regional distribution of iron was similar between chimpanzees and humans but differed from patterns previously reported in non-primate mammals and more distantly related primates (59–61).

In contrast to the similarity in spatial distribution, the two species showed markedly different age-related trajectories of iron accumulation. Iron accumulated significantly faster in the human brain, resulting in higher levels being reached at younger ages. We also identified significant sex differences in chimpanzees, with females showing higher brain iron levels than males, a phenomenon not observed in humans. Each of these findings is discussed in detail below.

### Conserved inter-regional pattern of brain iron accumulation in chimpanzees and humans

We found a striking similarity in the inter-regional pattern of brain iron accumulation in humans and chimpanzees, with the GP, SN and RN being the most iron-rich subcortical regions in adult brains of both species (Fig. 2). While the GP and SN rank consistently among the most iron-rich brain regions in many long-lived mammals (54, 59, 61–66), the high iron content of the RN in both humans and chimpanzees is particularly striking and, to our knowledge, has not previously been described in chimpanzees. In contrast, the RN does not appear to be comparably iron-rich in dogs, cats, or macaques and marmosets (59, 60), as indicated by lower iron staining and lower R2* values reported in these species. In humans and, as demonstrated here, in chimpanzees, iron levels in the RN approach those observed in the GP and SN. Thus, the similarity in RN iron accumulation between humans and chimpanzees, not observed in more distantly related species, points to an evolutionarily novel feature of iron homeostasis within hominoids.

The RN is a subcortical structure involved in motor control that has undergone substantial functional, structural, and connectivity changes during primate evolution (67, 68). It comprises two major subdivisions, the magnocellular and parvocellular parts, which differ in their cellular properties, anatomical connections, and functional roles (69, 70). In non-primate tetrapods, the magnocellular component and its rubrospinal projections play an important role in the control and coordination of tetrapedal limb movements (67). Across the primate lineages, the magnocellular component becomes progressively reduced, whereas the parvocellular component becomes increasingly prominent, with the human RN being dominated by the parvocellular subdivision (68, 71). In humans, RN is implicated in motor learning of complex tool use and support of goal directed motor action (72, 73). This reorganization is accompanied by changes in the connectivity and functional organization of the RN, reflecting the increasing contribution of cortico-rubral and cerebellar circuits (72, 74). Chimpanzees, like humans, are capable of sophisticated tool use and substantial bipedal locomotion.

The observation that the RN underwent substantial evolutionary remodeling while exhibiting a similarly distinctive pattern of iron accumulation in humans and chimpanzees raises the question whether these processes are linked. Although the presented data does not establish a functional relationship between RN specialization and iron homeostasis, the conservation of high RN iron levels in these species suggests that the regulation and utilization of iron in this region may have accompanied, or contributed to, its evolutionary specialization.

### High adult levels of brain iron: the cost of prolonged lifespan in hominoids

Thanks to the quantitative nature of qMRI we were able to compare the absolute levels of brain iron in chimpanzees and humans across their lifespans. At birth, iron levels were low in both species and remarkably similar across subcortical regions (Supplementary Fig. 7) (11). Moreover, these values were of the same order of magnitude as those reported in other species, including short-lived mammals like rodents (15 - 25 µg/g) and even fish (66, 75, 76). Thus, the relatively low level of brain iron at birth and during first years of life appears to be a broadly conserved feature across species with very different lifespans.

In adulthood, absolute iron levels were also broadly comparable between chimpanzees (R2* ∼ 30 to 80 1/s corresponding to about 80 to 300 µg/g) and humans (60 to 250 µg/g) (11). However, this comparison should be interpreted with caution. Direct comparison of qMRI-derived R2* values are limited by methodological differences between datasets, including the potential influence of tissue fixation on the R2*. In addition, the number of chimpanzee brains available for analysis was limited, while inter-individual variation in brain iron is substantial, similar to the variation of approximately 60% reported among adult humans. Thus, although our data support similar absolute levels of brain iron in adult chimpanzees and humans, the confidence of this cross-species comparison is limited by both methodological and biological sources of variability.

The similarity in absolute iron levels at birth and in adulthood of both species may provide insights into the biological processes underlying age-related brain iron accumulation. Brain non-heme iron exists in several functionally distinct pools, including iron incorporated into enzymes involved in cellular energy metabolism and neurotransmitter synthesis, iron present in iron–sulfur clusters, and iron associated with the iron transport protein transferrin. These pools are essential for fundamental cellular processes and are likely to be established early in development, providing a relatively conserved baseline requirement for brain function across species (57). In contrast, a substantial proportion of iron in the adult brain is stored in ferritin which sequesters excess iron and regulates its availability, or accumulates in neuromelanin and hemosiderin, which represent relatively passive iron deposits. This storage iron is likely to progressively accumulate with age and may therefore account for most of the increase in total brain iron observed over the lifespan. Thus, the age-related accumulation of brain iron may reflect the progressive load of a stored iron pool superimposed on a relatively conserved baseline pool of functionally required iron.

The similar low iron levels observed across species in the first years of life, together with the comparable absolute levels in long-living adult chimpanzees and humans, suggest that the accumulation of stored iron is not simply scaled to the lifespan. Rather, our findings in light of previous histological observations (11), support the hypothesis that iron accumulation represents a fundamental slow process on a timescale of decades for many species despite substantial differences in lifespan.

### Lifespan dynamics of iron accumulation: faster ‘rusting’ of the human brains

Despite the similar spatial patterns and similar levels of subcortical iron in chimpanzees and humans, we observed a remarkable difference in the time constants of the iron increase. Iron accumulated substantially faster in the human brain, with the time constant in the GP being almost threefold shorter than in chimpanzees (Fig. 3) (11, 78). Interestingly, the fastest and most pronounced accumulation of iron in humans was observed in the GP, despite iron-rich nuclei generally accumulating iron more slowly than other nuclei (see the positive correlation between scaling parameters and time constants in Supplementary Fig. 7B). Although adult chimpanzees and humans show similar spatial patterns and comparable absolute levels of brain iron, the human brain reaches higher iron levels at a considerably younger age and is thus exposed to high iron levels earlier and for longer periods through the lifespan.

The mechanisms underlying the faster iron accumulation in the human brain remain unclear, but several possibilities can be considered. For example, this could result from greater iron influx, reduced clearance, or differences in iron storage and recycling. The human brain has a higher total metabolic rate than that of great apes, which could potentially increase the demand for metabolically active iron (40, 79, 80). However, because metabolic rate per unit brain volume is similar between humans and chimpanzees, differences in metabolic iron requirements alone would not readily explain the faster accumulation observed in humans (40). Differences in brain organization may also contribute. Humans have a relatively larger cortex compared with the subcortical structures, potentially placing greater demands on subcortical systems involved in neurotransmitter synthesis and other metabolically demanding processes (81). Alternatively, differences in diet may influence brain iron homeostasis. The greater availability of dietary iron and the high sugar content characteristic of modern Western diets are potential contributors, and experimental studies in humans and macaques have reported increased brain iron following high-sugar diets (44, 82). Comparative studies of iron import, storage, recycling, and export pathways – including transcriptomic and proteomic analyses – may help identify the mechanisms underlying the faster accumulation of iron in the human brain.

Importantly, the time constants presented here are expressed in chronological years and are not corrected for species differences in lifespan and epigenetic ageing trajectories. While age-related DNA methylation patterns at conserved CpG sites (genomic regions with a high density of cytosine-guanine dinucleotides) are shared across mammals, comparative studies have also identified species-specific patterns of epigenetic ageing (83, 84). For example, Guevara et al. investigated ∼20,000 CpG sites conserved between humans and chimpanzees and found that age-related methylation changes occur faster in chimpanzees than humans at most of these sites (85). Cross-species methylation analyses can thus provide age estimates and conversion models to align chimpanzee and human ages on a biological rather than chronological timescale. On the other hand, studies that leverage timings of developmental, behavioral and anatomical milestones in humans and chimpanzees can also be used to estimate a rough biological equivalence between species. One such study estimated that a 55 year old human would correspond to a 47 year old chimpanzee, suggesting ∼1.2 chimpanzee years per human year (39). A similar study by Berto et al. (86) used a separate set of life traits (e.g., maximum life span, sexual maturity, weaning) to derive a linear model for age comparisons between humans, chimpanzees and macaques. Importantly, such approaches are limited by the number and set of life traits included in the model and should not be interpreted as a universal conversion method. Overall, applying biologically-informed age alignment methods can enable more accurate cross-species comparisons, and may further accentuate the difference in lifetime exposure to elevated brain iron between the two species.

The accelerated accumulation of iron in humans has important implications for brain aging (15, 21). Excess or poorly sequestered iron can participate in redox reactions and promote the generation of reactive oxygen species, with mitochondria being particularly vulnerable to iron-associated oxidative damage (9, 16–18, 87, 88). Chronic exposure to elevated iron may therefore contribute to the cumulative burden that accompanies aging and potentially increase vulnerability to neurodegenerative processes. The substantially shorter time constant of iron accumulation in the human brain suggests that humans experience elevated brain iron earlier in life and for a greater proportion of their lifespan, potentially making iron accumulation an important component of the evolutionary cost of extended longevity.

### Sex differences in iron homeostasis: decrease of sexual brain dimorphism in humans

Another notable observation was a pronounced sex difference in brain iron in chimpanzees, in contrast to the lack of a consistent sex difference observed in humans (Fig. 4). Brain iron levels were approximately 30% higher in female than in male chimpanzees. In humans, studies have not provided consistent evidence for sex differences in brain iron; only some reports showing a tendency towards the opposite effect of decreased iron in women (35, 78, 89–95). These lower brain iron levels in women have been attributed, at least in part, to lower systemic iron availability during the reproductive years, associated with menstrual blood loss. Interestingly, female chimpanzees also menstruate and have lower systemic iron levels than males yet showed substantially higher brain iron levels in our study (96–98). This discrepancy suggests that systemic iron availability alone cannot account for the sex difference in brain iron and points to additional mechanisms regulating the brain’s iron homeostasis.

Sex hormones are known to influence iron metabolism and may contribute to sex differences in brain phenotypes (99). Chimpanzees exhibit greater sexual dimorphism than humans for several phenotypic and behavioral traits than humans, raising the possibility that sex-dependent hormonal effects on brain metabolism and iron homeostasis may also be more pronounced (100). The mechanisms underlying the sex differences observed in this study require further investigation. Nevertheless, chimpanzees may provide a valuable comparative model for understanding how sex-specific regulation of brain metabolism and iron homeostasis contributes to differences in vulnerability to age-related brain changes and neurodegenerative disease.

### Limitations

This work has several limitations. First, the number of chimpanzee brains in this study was limited and there is an age gap between 20 and 30 years, due to the opportunistic nature of the brain collection. This is reflected in weak Bayes factors (about 1.5) and high uncertainty of estimated time constants. The dataset shows an uneven distribution across sexes and age groups, with 14 males and 8 females. Notably, 7 males but only 2 females were 15 years and below, while the older group (≥40 years) included 6 females but only 3 males, making sex-specific estimates of lifespan iron accumulation impossible in the chimpanzee dataset.

For a few of the wild chimpanzees, the veterinarians estimated their age based on body structure, dentition, and other factors (17). These estimations introduce additional variability into the data, which results in the broad width of posterior parameter distribution, but are unlikely to introduce biases in estimated time constant parameters between subcortical regions. Moreover, differences in the time between death and brain extraction, as well as the initial fixation process could have increased inter-individual variability.

An additional limitation arises from the comparison of post mortem chimpanzee data with in vivo human data as formalin fixation may increase the R2* by up to 14 % (101). Furthermore, measurements of iron levels via R2* may be also biased by changing myelin concentrations. An additional exponential saturation of myelin contribution with a shorter time constant would bias our estimate of the time constant for the iron accumulation towards smaller time constants.

### Conclusion

Taken together, our findings reveal both evolutionary conservation and divergence in brain iron accumulation, providing new insights into a fundamental process accompanying brain aging. The changes in inter-regional distribution of iron in chimpanzees and humans as compared to monkeys parallels the evolutionary remodeling of brain structure and function, while the reduced sexual dimorphism characteristic of humans is accompanied by more similar patterns of brain iron accumulation between the sexes. In contrast, the substantially faster accumulation of iron in the human brain distinguishes human brain aging from that of our closest living relatives. This accelerated accumulation may result in earlier and more prolonged exposure to elevated brain iron and consequently contribute to the increased vulnerability of the aging human brain to oxidative stress and neurodegenerative processes.

## Materials and Methods

### Chimpanzee brain samples

22 whole chimpanzee brains (age 0.1 – 56 years, 8 females) were collected post mortem from European zoos, sanctuaries, and African field sites within the Evolution of Brain Connectivity project (45, 46). The protocol for tissue collection was approved by the Max Planck Society’s Ethics Committee. Detailed information about the animals, including age, sex, cause of death, and post mortem interval before fixation, is provided in the Supplements, Table 1. Most brains were extracted within 24 hours post mortem. The brains were fixed in 4% paraformaldehyde solution in phosphate-buffered saline (PBS) for up to 12 weeks. Prior to scanning, brains were transferred to PBS (pH 7.4) with 0.1% sodium azide for at least two weeks to remove paraformaldehyde monomers. The details about extraction and fixation procedure can be found in Gräßle et al (45).

### Ultra-high resolution quantitative MRI

For scanning, each brain was embedded in the proton-free liquid Fomblin, within an ovoid acrylic container. Iron distribution and iron accumulation were examined using multi-parametric mapping (MPM; (47, 102)) on a whole body 7T MRI scanner (Siemens Healthineers, Erlangen, Germany) with a 32-channel transmit-receive human head coil (Nova Medical, Wilmington, MA). Three 3D multi-echo fast low angle shot (FLASH) scans with longitudinal relaxation rate (T1), proton-density (PD) and magnetization-transfer (MT) weightings were acquired with the following parameters (59): field of view (FOV) 118 x 135 x 86 mm^3^; matrix size 378 x 432 x 288 (∼300 µm isotropic resolution); bandwidth BW = 331 Hz/pixel; 12 equidistant echo times TE between 3.63 ms and 41.69 ms; *Δ*TE = 3.56 ms; repetition time TR = 70 ms; excitation flip angles = 84° (T1-weighted), 18° PD- and MT-weighted); MT pulse: Gaussian 3 kHz offset, nominal flip angle 700°. The sample temperature was kept at 30 ± 2°C during acquisition. The static magnetic field B_0_ was mapped using a dual gradient echo sequence (matrix size 96 x 96 x 64; TR = 1020 ms; TE = 10 and 11.02 ms, flip angle = 20°). The B_1_-field was corrected using images acquired with the receive coil and the transmit coil in receive mode. The RF transmit field B_1_^+^ was mapped by the SE/STE EPI method at an isotropic resolution of 4 mm (matrix size: 64 x 48 x 48; TR = 500 ms; TE = 40.54 ms; mixing time = 34.91 ms; flip angles 330° to 120° in steps of -15°; GRAPPA acceleration factor 2 x 2). We used the hMRI toolbox (in Matlab 9.10-R2021a) to compute maps of the magnetization transfer saturation (MTsat), effective transverse relaxation rate (R2*), proton density (PD) and longitudinal relaxation rate (R1) (45, 52, 103–105).

### Automatic subcortical segmentation using MASSP

To segment the chimpanzee brains the MASSP 2.0 algorithm was applied (53). The algorithm can segment 34 different subcortical structures using multiple quantitative MRI maps, PD, R1, R2*, MTsat for the segmentation because different subcortical structures are best delineated in different MRI contrasts. MASSP combines location, shape, smoothness and intensity priors with multimodal MRI acquisitions to recover a detailed map of the human subcortex (52). In order to apply MASSP to the chimpanzee, we transformed its anatomical priors from a human to a chimpanzee qMRI atlas, generated by co-registering a subset of 8 subjects (5 males, 3 females, ages 18 - 52 years) to the Juna chimpanzee atlas upsampled to 0.25mm resolution (106). The transformation between human and chimpanzee template was computed with ANTs (104) using iterative non-linear deformations each with high levels of regularization to maintain local anatomical consistency. The MASSP anatomical priors were deformed to the new Juna template space and new intensity priors were sampled directly from the averaged qMRI contrasts of the template. Individual chimpanzee brains were co-registered to the Juna qMRI template and processed with MASSP using the new priors, thus providing human-homologue definitions of subcortical anatomical structures.

### Manual corrections and validations

The masks generated by MASSP were visually inspected for quality assurance, focusing on the eight regions of interest (STN, SN, RN, GPI, GPE, THA, AMG and STR). During this process, it was determined that, for five individuals, reliable or sufficient-quality segmentations could not be achieved, especially in the brainstem region. This limitation is not related to MASSP, but the extraction of brains can result in the brainstem being damaged, bent, or truncated at higher levels, which then provides the MASSP algorithm with insufficient orientation cues or leading to the complete absence of certain regions.

The automatic segmentations for all subjects generally yielded good to very good results based on visual inspections. One male chimpanzee, 12-years-old, had to be excluded from the analysis of RN and SN because the midbrain was completely missing. Another very young male, 1-year-old, was excluded from the manual RN segmentation because there was insufficient contrast to detect the boundaries. There was a systematic shift observed at the border between the GP and the PUT, where the PUT often extended a few millimeters into the area of the GP pars externa.

In addition to segmentation challenges specific to MASSP, some errors arose due to lower tissue quality. Five animals, extracted in the field, exhibited damage to the midbrain due to brain extraction difficulties and prolonged post mortem intervals before fixation (20 - 24 h). These issues particularly affected regions like the RN and SN, which showed less precise segmentation results in ten out of 22 animals. Given the importance of these regions for studying iron accumulation in the brain, they were manually segmented for 20 chimpanzees (RN) and 21 chimpanzees (SN). Low dice coefficients highlight the importance of the manual segmentation for both small nuclei to ensure accuracy and reliability (Supplementary Table 5).

### Iron quantification using X-ray fluorescence microscopy

For the validation of R2* as an iron-sensitive proxy, we used quantitative iron mapping by µXRF at PETRA III beamline P06 at Deutsches Elektronen-Synchrotron DESY, Hamburg, Germany. For this, 10 µm thin coronal sections of five post mortem chimpanzee brains were mounted in a polymer foil (DePeX, Merck Millipore, Darmstadt, Germany) into aluminum frames. Photons with an energy of 12 keV at a flux of 3*10^11^ photons/s and focused onto an area of 2*0.7µm^2^ were used to excite the inner electrons in the sample’s atoms. An energy dispersive silicon drift detector (Vortex ME4, 350µm Si, SII Nanotechnology, Northridge, USA) captured the characteristic fluorescence photons that were used to map individual elements.

Quantitative iron maps spanning about 7*8mm^2^ at 10*10µm^2^ resolution were obtained using a fitting algorithm implemented in PyMca and calibration against a µXRF standard (AXO RG-200-0510-C00-X, AXO Dresden GmbH, Dresden, Germany).

The RN was manually segmented as a round structure using histological stainings including staining for tyrosine hydroxylase. Differences in iron concentration between the RN and a surrounding area with a width of about 0.5 mm were used for the ODR in Fig. 1

(Supplementary Fig. 1). Further methodological details can be found in Brammerloh et al. (105).

### Human datasets

Human qMRI data spanning the entire lifespan are rare, particularly due to the lack of children and adolescent data. To address the scarcity of human lifespan qMRI data, two distinct human datasets were used in this study for the comparison with chimpanzee data. The first is a histological dataset from Hallgren and Sourander (11) and the second one is the open-access qMRI dataset from Miletic et al. (35).

Hallgren and Sourander analyzed iron levels in post mortem brains of 98 donors ranging in age from birth to 96 years. They reported lifespan trajectories for iron in three subcortical regions (GP, PUT, and THA) which were compared to those in chimpanzees, as well as several cortical areas, including the motor and sensory cortices (11). In contrast, Miletic et al. utilized in vivo qMRI measurements at a 7T scanner, studying a cohort of 105 subjects aged 18 to 80 years. Their study employed the MASSP algorithm for human data, enabling segmentation of 17 subcortical regions that could be directly compared to the chimpanzee data (35). By combining these datasets, it was possible to bridge the gaps in human lifespan qMRI data, providing a comprehensive foundation for the comparative analysis.

To enable a qualitative comparison with the qMRI dataset (35), a filtering approach based on z-scores was applied to the human cohort in order to match age of the chimpanzees (*μ* = *41*.*25*, *σ* = *9*.*688*) (103).

Individuals with z-scores within a range of −*1*.*6* ≤ *z* ≤ *1*.*6* resulted in a filtered dataset comprising 21 females and 17 males (*μ* = *41*.*34*, *σ* = *9*.*435*). To ensure a consistent comparison with the human dataset (35), which reports the striatum as a single entity, we merged our separate segmentations of PUT and caudate nucleus into a single striatal region.

For illustrative purposes, Figure 4 uses another human dataset that was acquired using a similar MRI protocol (7T Siemens Terra, 0.6 mm isotropic resolution, 8Tx/32Rx Nova Coil) (107).

### Bayesian exponential saturation model

We used an exponential saturation model introduced by Hallgren and Sourander to characterize the iron accumulation (*Fe)* and *R2\** increase (11):

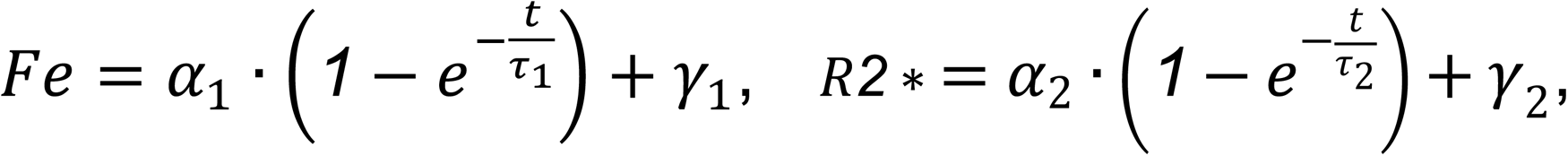

Here *t* is the age in years, *γ_i_* is the iron level (R2*) at birth, *α_i_* is the overall change across the lifespan and *τ_i_* is the time constant of iron accumulation. Given the relatively low data density available from the sample of 22 chimpanzee brains compared to the 98 humans, a Bayesian model was applied. For modeling the trajectory of human THA, we only included individuals with age < 60 years, because a decrease in iron in age was reported (11), not appropriately described by exponential saturation model. The dependent variable is the iron concentration (or relaxation rate R2*), the independent variables are the parameters *α*, *τ*, *γ* and the standard deviation of iron concentrations (or R2*) *σ*. A Gaussian likelihood function with mean *y* was chosen to model the iron concentration as a function of age. Broad priors were selected for modeling the iron concentration: parameter *α* uniformly distributed between 10 and 300 µg/g, based on the order of magnitude from previous data (11) and the *γ* uniformly between 0 and 50 µg/g, order of magnitude as reported in (11)). Similar broad priors were chosen for modeling R2*: parameter *α* uniformly between 10 and 300 1/s, parameter *γ* uniformly between 0 and 50 1/s. For the time constant, a Gaussian distribution (µ =16 years, standard deviation of 25 years) was used for both models, derived from time constants reported in humans (11). The noise *σ* was modeled as a linearly increasing *σ* = *u* + *v* ∗ *t*, where *u* and *v* were half normal distributions with standard deviation 10 µg/g for *u* and 1 µg/g for *v* (and 10 and 1 1/s respectively). 2000 samples were drawn, with the first 2000 discharged for tuning of each of the 8 chains. The posterior distributions of the time constant were compared for inter-species differences by subtracting the chimpanzee posterior from the human posterior and evaluating the contrast of these distributions (55). If the contrast distribution is centered around zero, it is concluded that no significant differences exist in the posterior distributions. The Bayesian model was implemented in PyMC v.5.16.1 in python and visualized using Arviz v.0.18.0.

Unless stated otherwise, the analysis was performed in Python 3.10.9 including the common libraries Scipy 1.10. (ODR, pearsonr), Numpy 1.23.5, Pandas 1.5.3 and Matplotlib 3.7.

## Acknowledgments

This is an EU Joint Program - Neurodegenerative Disease Research (JPND) project. The project is supported through the following funding organizations under the aegis of JPND - https://neurodegenerationresearch.eu, the Federal Ministry of Education and Research (BMBF) under support code 01ED2210, and the Federal Ministry of Research, Technology and Space (BMFTR) under grant number 01ED2508. The project has received funding from the Deutsche Forschungsgemeinschaft (DFG, German Research Foundation) –project no. 347592254 (WE 5046/4-2 and KI 1337/2-2) and was funded by the Max Planck Society under the inter-institutional funds of the president of the Max Planck Society for the Hominoid Brain Connectomics (EBC) Project (M.IF.NEPF8103 and M.IF.EVAN8103).

We acknowledge DESY (Hamburg, Germany), a member of the Helmholtz Association HGF, for the provision of experimental facilities. Parts of this research were carried out at PETRA III and we would like to thank K. V. Falch and J. Garrevoet for assistance in using the microprobe at beamline P06. Beamtime was allocated for proposal I-20211534. This research was supported in part through the Maxwell computational resources operated at DESY.

Felix Büttner was supported by the International Max Planck Research School on Cognitive Neuroimaging.

## EBC Consortium

https://www.eva.mpg.de/ecology/projects-and-research-groups/evolution-of-brain-connectivity/

Gökberk Alagöz (Max Planck Institute for Psycholinguistics, Nijmegen, Netherlands)

Bala Amarasekaran (Tacugama Chimpanzee Sanctuary, Freetown, Sierra Leone)

Caroline Asiimwe (Budongo Conservation Field Station, Uganda)

Daniel Aschoff (German Primate Center, Göttingen, Germany)

Pierre-Louis Bazin (Full brain picture Analytics, Leiden, Netherlands)

Felix Büttner (Max Planck Institute for Human Cognitive and Brain Sciences, Leipzig, Germany)

Dennis Brückner (DESY, Hamburg, Germany)

Penelope Carlier (Tai Chimpanzee Project, CSRS, Abidjan, Côte d’Ivoire)

Julian Chantrey (Veterinary Pathology and Preclinical Sciences, University of Liverpool, UK)

Maëlig Chauvel (Max Planck Institute for Human Cognitive and Brain Sciences, Leipzig, Germany)

Catherine Crockford (Max Planck Institute for Evolutionary Anthropology, Leipzig, Germany)

Tobias Deschner (Institute for Cognitive Sciences, University of Osnabrück, Germany; Ozouga, Loango Chimpanzee Project, Loango National Park, Gabon, Max Planck Institute for Evolutionary Anthropology, Leipzig, Germany)

Ariane, Düx (Robert Koch Institute, Berlin, Germany; Helmholtz Institute for One Health, Helmholtz Centre for Infection Research, Greifswald, Germany)

Lama Eraj (Max Planck Institute for Human Cognitive and Brain Sciences, Leipzig, Germany)

Geraldine Escoubas (Max Planck Institute for Evolutionary Anthropology, Leipzig, Germany; Loango Chimpanzee Project, Loango National Park, Gabon)

Gerald Falkenberg (DESY, Hamburg, Germany)

Pawel Fedurek (School of Psychology, University of Stirling, UK; Budongo Conservation Field Station, Masindi, Uganda)

Alejandra Romero Forero (Tacugama Chimpanzee Sanctuary, Freetown, Sierra Leone)

Simon E. Fisher (Max Planck Institute for Psycholinguistics, Nijmegen, Netherlands; Donders Institute for Brain, Cognition, and Behaviour, Nijmegen, Netherlands)

Angela D. Friederici (Max Planck Institute for Human Cognitive and Brain Sciences, Leipzig, Germany)

Zoro B. GoneBi (Department of Bioscience, University Felix Houphouet-Boigny, Abidjan, Côte d’Ivoire; Tai Chimpanzee Project, CSRS, Abidjan, Côte d’Ivoire)

Tobias Gräßle (Helmholtz Institute for One Health, Helmholtz Centre for Infection Research, Greifswald, Germany; Robert Koch Institute, Berlin, Germany)

Philipp Gunz (Max Planck Institute for Evolutionary Anthropology, Leipzig, Germany)

Daniel Hanus (Zoo Leipzig, Leipzig, Germany)

Jenny E. Jaffe (Robert Koch Institute, Berlin, Germany; Tai Chimpanzee Project, CSRS, Abidjan, Côte d’Ivoire)

Carsten Jäger (Max Planck Institute for Human Cognitive and Brain Sciences, Leipzig, Germany)

Anna Jauch (Paul Flechsig Institute, Center of Neuropathology and Brain Research, Leipzig University, Leipzig, Germany)

Evgeniya Kirilina (Max Planck Institute for Human Cognitive and Brain Sciences, Leipzig, Germany)

Kathrin Kopp (Max Planck Institute for Evolutionary Anthropology, Leipzig, Germany)

Fabian H. Leendertz (Helmholtz Institute for One Health, Helmholtz Centre for Infection Research, Greifswald, Germany; Robert Koch Institute, Berlin, Germany)

Ilona Lipp (Max Planck Institute for Human Cognitive and Brain Sciences, Leipzig, Germany)

Matyas Liptovszky (Twycross Zoo, UK)

Patrice Makouloutou Nzassi (Institut de Recherche en Ecologie Tropicale, Libreville, Gabon) Kerstin Mätz-Rensing (German Primate Center, Göttingen, Germany)

Matthew McLennan (Bulindi Chimpanzee and Community Project, School of Social Sciences, Oxford Brooks University, UK)

Richard McElreath (Max Planck Institute for Evolutionary Anthropology, Leipzig, Germany)

Sophie Moittie (Twycross Zoo, UK) Torsten Møller (Kolmarden Zoo, Sweden)

Markus Morawski (Paul Flechsig Institute, Center of Neuropathology and Brain Research, Leipzig University, Leipzig, Germany)

Karin Olofsson-Sannö (National Veterinary Institute, Uppsala, Sweden)

Simone Pika (Osnabrück University, Osnabrück, Germany; Ozouga Chimpanzee Project, Loango National Park, Gabon)

Kerrin Pine (Max Planck Institute for Human Cognitive and Brain Sciences, Leipzig, Germany)

Andrea Pizarro (Tacugama Chimpanzee Sanctuary, Freetown, Sierra Leone)

Kamilla Pleh (Robert Koch Institut, Berlin, Germany: Tai Chimpanzee Project, CSRS, Abidjan, Côte d’Ivoire) Jessica Rendel (Twycross Zoo, UK)

Liran Samuni (Max Planck Institute for Evolutionary Anthropology, Leipzig, Germany)

Anne Schieder (Max Planck Institute for Human Cognitive and Brain Sciences, Leipzig, Germany)

Mark Stidworthy (International Zoo Veterinary Group, Keighley, UK)

Lara Southern (Institute for Cognitive Sciences, Osnabrück University, Germany; Ozouga, Loango Chimpanzee Project, Loango National Park, Gabon)

Tanguy Tanga (Institut de Recherche en Ecologie Tropicale, Libreville, Gabon; Ozouga, Loango Chimpanzee Project, Loango National Park, Gabon)

Reiner Ulrich (Institute for Veterinary Pathology, Leipzig University)

Steve Unwin (Wildlife Health Australia, Sydney, Australia)

Sue Walker (Chester Zoo, UK)

Nikolaus Weiskopf (Max Planck Institute for Human Cognitive and Brain Sciences, Leipzig, Germany)

Roman M. Wittig (Max Planck Institute for Evolutionary Anthropology, Leipzig, Germany)

Kim Wood (Welsh Mountain Zoo, UK)

Klaus Zuberbuehler (Institute of Biology, University of Neuchatel, Switzerland; Budongo Conservation Field Station, Masindi, Uganda)

## Footnotes

1 The value 0.0526 ± 0.0011 1/s 1/(µg/g dry tissue weight (dtw) reported in Table 1 in Stüber et al. (51) was converted to wtw, by multiplying with a factor of 5, assuming 80% water fraction in gray matter.

2 Historical note on the citation of Spatz (1922) (54): This citation specifically refers to Spatz’s 1922 study of cerebral iron distribution, published before the establishment of the National Socialist regime and before Aktion T4 began. Some of the neuropathological material examined at the time originated from executed individuals, reflecting contemporary - and by modern standards ethically problematic - practices concerning the acquisition and use of human brain tissue. Spatz subsequently became involved in the Nazi system and in neuropathological research involving victims of Nazi euthanasia killings. The present citation is limited to the scientific observation reported in the 1922 work and should not be construed as an endorsement of Spatz’s later activities or as overlooking the ethical problems surrounding the provenance of historical human brain material.

## References

1. F. Isidro, Brain aging and Alzheimer’s disease, a perspective from non-human primates. Aging 16, 13145–13171 (2024).

2. S. Kutwad, S. Khankal, A. Prabhu, Ageing in animals: Alzheimer’s like disease. Res. 2, 101076 (2025).

3. S. Vickery, et al., The uniqueness of human vulnerability to brain aging in great ape evolution. Sci. Adv. 10, eado2733 (2024).

4. C. C. Sherwood, et al., Aging of the cerebral cortex differs between humans and chimpanzees. Proc. Natl. Acad. Sci. 108, 13029–13034 (2011).

5. F. A. Zucca, et al., Interactions of iron, dopamine and neuromelanin pathways in brain aging and Parkinson’s disease. Prog. Neurobiol. 155, 96–119 (2017).

6. P. M. Cogswell, et al., Associations of quantitative susceptibility mapping with Alzheimer’s disease clinical and imaging markers. NeuroImage 224, 117433 (2021).

7. M. K. Edler, et al., Neuron loss associated with age but not Alzheimer’s disease pathology in the chimpanzee brain. Philos. Trans. R. Soc. B Biol. Sci. 375, 20190619 (2020).

8. M. Gearing, G. W. Rebeck, B. T. Hyman, J. Tigges, S. S. Mirra, Neuropathology and apolipoprotein E profile of aged chimpanzees: implications for Alzheimer disease. Proc. Natl. Acad. Sci. 91, 9382–9386 (1994).

9. D. J. Hare, S. Ayton, A. I. Bush, P. Lei, A delicate balance: Iron metabolism and diseases of the brain. Front. Aging Neurosci. 5 (2013).

10. R. J. Ward, F. A. Zucca, J. H. Duyn, R. R. Crichton, L. Zecca, The role of iron in brain ageing and neurodegenerative disorders. Lancet Neurol. 13, 1045–1060 (2014).

11. B. Hallgren, P. Sourander, The effect of age on the non-haemin iron in the human brain. J. Neurochem. 3, 41–51 (1958).

12. K. Jomova, D. Vondrakova, M. Lawson, M. Valko, Metals, oxidative stress and neurodegenerative disorders. Mol. Cell. Biochem. 345, 91–104 (2010).

13. E. Ficiarà, I. Stura, C. Guiot, Iron Deposition in Brain: Does Aging Matter? Int. J. Mol. Sci. 23, 10018 (2022).

14. P. Dusek, T. Hofer, J. Alexander, P. M. Roos, J. O. Aaseth, Cerebral Iron Deposition in Neurodegeneration. Biomolecules 12, 714 (2022).

15. A. Daugherty, N. Raz, Age-related differences in iron content of subcortical nuclei observed in vivo: A meta-analysis. NeuroImage 70, 113–121 (2013).

16. L. Zecca, M. B. H. Youdim, P. Riederer, J. R. Connor, R. R. Crichton, Iron, brain ageing and neurodegenerative disorders. Nat. Rev. Neurosci. 5, 863–873 (2004).

17. A. Wypijewska, et al., Iron and reactive oxygen species activity in parkinsonian substantia nigra. Parkinsonism Relat. Disord. 16, 329–333 (2010).

18. Y. Chen, et al., The interplay of iron, oxidative stress, and α-synuclein in Parkinson’s disease progression. Mol. Med. 31, 154 (2025).

19. M. Gerlach, D. Ben-Shachar, P. Riederer, M. B. H. Youdim, Altered Brain Metabolism of Iron as a Cause of Neurodegenerative Diseases? J. Neurochem. 63, 793–807 (1994).

20. S. Lehéricy, E. Roze, C. Goizet, F. Mochel, MRI of neurodegeneration with brain iron accumulation. Curr. Opin. Neurol. 33, 462–473 (2020).

21. T. A. Rouault, Iron metabolism in the CNS: implications for neurodegenerative diseases. Nat. Rev. Neurosci. 14, 551–564 (2013).

22. Y. Ke, Z. M. Qian, Iron misregulation in the brain: a primary cause of neurodegenerative disorders. Lancet Neurol. 2, 246–253 (2003).

23. L. Haider, et al., Multiple sclerosis deep grey matter: the relation between demyelination, neurodegeneration, inflammation and iron. J. Neurol. Neurosurg. Psychiatry 85, 1386–1395 (2014).

24. C. J. Riedl, et al., Inflammation alters myeloid cell and oligodendroglial iron-handling in multiple sclerosis. Acta Neuropathol. Commun. 13, 124 (2025).

25. S. Hametner, et al., Iron and neurodegeneration in the multiple sclerosis brain. Ann. Neurol. 74, 848–861 (2013).

26. D. J. Piñero, J. R. Connor, Iron in the Brain: An Important Contributor in Normal and Diseased States. The Neuroscientist 6, 435–453 (2000).

27. E. M. Haacke, et al., Imaging iron stores in the brain using magnetic resonance imaging. Magn. Reson. Imaging 23, 1–25 (2005).

28. P. Ramos, et al., Iron levels in the human brain: A post-mortem study of anatomical region differences and age-related changes. J. Trace Elem. Med. Biol. 28, 13–17 (2014).

29. A. Völkl, G. Ule, Spureneemente im menschlichen Gehirn. Z Neurol 331–338 (1972).

30. J. Lan, D. H. Jiang, Excessive iron accumulation in the brain: A possible potential risk of neurodegeneration in Parkinson’s disease. J. Neural Transm. 104, 649–660 (1997).

31. P. Péran, et al., Volume and iron content in basal ganglia and thalamus. Hum. Brain Mapp. 30, 2667–2675 (2009).

32. M. F. Callaghan, et al., Widespread age-related differences in the human brain microstructure revealed by quantitative magnetic resonance imaging. Neurobiol. Aging 35, 1862–1872 (2014).

33. W. Li, et al., Differential developmental trajectories of magnetic susceptibility in human brain gray and white matter over the lifespan. Hum. Brain Mapp. 35, 2698–2713 (2014).

34. Y. Zhang, et al., Longitudinal atlas for normative human brain development and aging over the lifespan using quantitative susceptibility mapping. NeuroImage 171, 176–189 (2018).

35. S. Miletić, et al., Charting human subcortical maturation across the adult lifespan with in vivo 7 T MRI. NeuroImage 249, 118872 (2022).

36. H. Spence, C. J. McNeil, G. D. Waiter, The impact of brain iron accumulation on cognition: A systematic review. PLOS ONE 15, e0240697 (2020).

37. G. Bartzokis, et al., Brain ferritin iron may influence age- and gender-related risks of neurodegeneration. Neurobiol. Aging 28, 414–423 (2007).

38. W. D. Hopkins, et al., A Comparative Study of Aging and Cortical Folding in Chimpanzees and Olive Baboons. Am. J. Primatol. 88, e70190 (2026).

39. M. Chauvel, et al., Evolution of the motor cortex microstructure and its lateralization: a comparative study of chimpanzees and humans. [Preprint] (2026). Available at: https://www.biorxiv.org/content/10.64898/2026.08.20.745984v1 [Accessed 4 November 2026].

40. S. Herculano-Houzel, Scaling of Brain Metabolism with a Fixed Energy Budget per Neuron: Implications for Neuronal Activity, Plasticity and Evolution. PLOS ONE 6, e17514 (2011).

41. M. J. Rudy, G. Salois, J. Cubello, R. Newell, M. Mayer-Proschel, Gestational iron deficiency affects the ratio between interneuron subtypes in the postnatal cerebral cortex in mice. Development 150, dev201068 (2023).

42. P. Hahn, et al., Age-dependent and gender-specific changes in mouse tissue iron by strain. Exp. Gerontol. 44, 594–600 (2009).

43. C. J. Charvet, Cutting across structural and transcriptomic scales translates time across the lifespan in humans and chimpanzees. Proc. R. Soc. B Biol. Sci. 288, 20202987 (2021).

44. C. E. Finch, S. N. Austad, Primate aging in the mammalian scheme: the puzzle of extreme variation in brain aging. AGE 34, 1075–1091 (2012).

45. T. Gräßle, et al., Sourcing high tissue quality brains from deceased wild primates with known socio-ecology. Methods Ecol. Evol. 14, 1906–1924 (2023).

46. A. D. Friederici, et al., Brain structure and function: a multidisciplinary pipeline to study hominoid brain evolution. Front. Integr. Neurosci. 17 (2024).

47. N. Weiskopf, L. J. Edwards, G. Helms, S. Mohammadi, E. Kirilina, Quantitative magnetic resonance imaging of brain anatomy and in vivo histology. Nat. Rev. Phys. 3, 570–588 (2021).

48. N. Weiskopf, et al., Quantitative multi-parameter mapping of R1, PD(*), MT, and R2(*) at 3T: a multi-center validation. Front. Neurosci. 7, 95 (2013).

49. I. Lipp, et al., B1+-correction of magnetization transfer saturation maps optimized for 7T postmortem MRI of the brain. Magn. Reson. Med. 89, 1385–1400 (2023).

50. C. Langkammer, et al., Quantitative MR Imaging of Brain Iron: A Postmortem Validation Study. Radiology 257, 455–462 (2010).

51. C. Stüber, et al., Myelin and iron concentration in the human brain: A quantitative study of MRI contrast. NeuroImage 93, 95–106 (2014).

52. P.-L. Bazin, A. Alkemade, M. J. Mulder, A. G. Henry, B. U. Forstmann, Multi-contrast anatomical subcortical structures parcellation. eLife 9, e59430 (2020).

53. P.-L. Bazin, et al., Automated parcellation and atlasing of the human subcortex with ultra-high resolution quantitative MRI. Imaging Neurosci. 3, imag_a_00560 (2025).

54. H. Spatz, Über den eisennachweis im gehirn, besonders in zentren des extrapyramidal-motorischen systems. I. Teil. Z. Gesamte Neurol. Psychiatr. 77, 261–390 (1922).

55. R. McElreath, *Statistical Rethinking: A Bayesian Course with Examples in R and Stan* (Chapman and Hall/CRC, 2016).

56. S. M. LeVine, The Azalea Hypothesis of Alzheimer Disease: A Functional Iron Deficiency Promotes Neurodegeneration. The Neuroscientist 30, 525–544 (2024).

57. H. E. Möller, et al., Iron, Myelin, and the Brain: Neuroimaging Meets Neurobiology. Trends Neurosci. 42, 384–401 (2019).

58. F. Büttner, et al., Single-cell quantification of the iron-neuromelanin balance in dopaminergic neurons across the lifespan. [Preprint] (2026). Available at: https://www.biorxiv.org/content/10.64898/2026.05.08.721830v1 [Accessed 20 August 2026].

59. A. Yoshida, F. Q. Ye, D. K. Yu, D. A. Leopold, O. Hikosaka, Visualization of iron-rich subcortical structures in non-human primates in vivo by quantitative susceptibility mapping at 3T MRI. NeuroImage 241, 118429 (2021).

60. J. Wu, et al., Developmental trajectory of magnetic susceptibility in the healthy rhesus macaque brain. NMR Biomed. 35, e4750 (2022).

61. K. S. Saleem, et al., High-resolution mapping and digital atlas of subcortical regions in the macaque monkey based on matched MAP-MRI and histology. NeuroImage 245, 118759 (2021).

62. K. S. Saleem, et al., Multimodal anatomical mapping of subcortical regions in marmoset monkeys using high-resolution MRI and matched histology with multiple stains. NeuroImage 281, 120311 (2023).

63. Q. Wen, et al., Ultra-High-Resolution in vitro MRI Study of Age-Related Brain Subcortical Susceptibility Alteration in Rhesus Monkeys at 9.4 T. Front. Aging Neurosci. 12 (2020).

64. C. Fischer, et al., Cerebral iron deposition in the Globus pallidus and Substantia nigra of aging dogs and cats presenting as bilateral hypointensity on T2w and iron-sensitive MRI sequences (SWI, T2*). Front. Vet. Sci. 13 (2026).

65. C. Francois, J. Nguyen-Legros, G. Percheron, Topographical and cytological localization of iron in rat and monkey brains. Brain Res. 215, 317–322 (1981).

66. C. A. DeBenedictis, et al., Concentrations of Essential Trace Metals in the Brain of Animal Species—A Comparative Study. Brain Sci. 10, 460 (2020).

67. G. A. Basile, et al., Red nucleus structure and function: from anatomy to clinical neurosciences. Brain Struct. Funct. 226, 69–91 (2021).

68. M. Stacho, et al., Phylogenetic reduction of the magnocellular red nucleus in primates and inter-subject variability in humans. Front. Neuroanat. 18 (2024).

69. T. P. Hicks, S. Onodera, The mammalian red nucleus and its role in motor systems, including the emergence of bipedalism and language. Prog. Neurobiol. 96, 165–175 (2012).

70. S. Onodera, T. P. Hicks, A comparative neuroanatomical study of the red nucleus of the cat, macaque and human. PloS One 4, e6623 (2009).

71. S. R. Krimmel, et al., The human brainstem’s red nucleus was upgraded to support goal-directed action. Nat. Commun. 16, 3398 (2025).

72. P. Gruber, D. J. Gould, The red nucleus: Past, present, and future. Neuroanatomy 9, 1–3 (2010).

73. C. Habas, R. Guillevin, A. Abanou, In Vivo Structural and Functional Imaging of the Human Rubral and Inferior Olivary Nuclei: A Mini-review. The Cerebellum 9, 167–173 (2010).

74. Y. Liu, et al., The human red nucleus and lateral cerebellum in supporting roles for sensory information processing. Hum. Brain Mapp. 10, 147–159 (2000).

75. E. L. Unger, B. C. Jones, L. E. Bianco, R. P. Allen, C. J. Earley, Diurnal variations in brain iron concentrations in BXD RI mice. Neuroscience 263, 54–59 (2014).

76. K. M. Erikson, D. J. Pinero, J. R. Connor, J. L. Beard, Regional Brain Iron, Ferritin and Transferrin Concentrations during Iron Deficiency and Iron Repletion in Developing Rats1. J. Nutr. 127, 2030–2038 (1997).

77. J. Schenck, Magnetic resonance imaging of brain iron. J Neurol Sci. 207, 99–102 (2003).

78. G. Li, et al., Age-dependent changes in brain iron deposition and volume in deep gray matter nuclei using quantitative susceptibility mapping. NeuroImage 269, 119923 (2023).

79. W. R. Leonard, M. L. Robertson, J. J. Snodgrass, C. W. Kuzawa, Metabolic correlates of hominid brain evolution. Comp. Biochem. Physiol. A. Mol. Integr. Physiol. 136, 5–15 (2003).

80. J. W. Mink, R. J. Blumenschine, D. B. Adams, Ratio of central nervous system to body metabolism in vertebrates: its constancy and functional basis. Am. J. Physiol.-Regul. Integr. Comp. Physiol. 241, R203–R212 (1981).

81. J. K. Rilling, Human and nonhuman primate brains: Are they allometrically scaled versions of the same design? Evol. Anthropol. Issues News Rev. 15, 65–77 (2006).

82. P. M. de C. C. Pereira, A. F. dos R. B. Vicente, Meat nutritional composition and nutritive role in the human diet. Meat Sci. 93, 586–592 (2013).

83. S. Horvath, et al., Epigenetic clock and methylation studies in the rhesus macaque. GeroScience 43, 2441–2453 (2021).

84. A. J. Jasinska, et al., Epigenetic clock and methylation studies in vervet monkeys. GeroScience 44, 699–717 (2022).

85. E. E. Guevara, et al., Age-associated epigenetic change in chimpanzees and humans. Philos. Trans. R. Soc. B Biol. Sci. 375, 20190616 (2020).

86. S. Berto, et al., Accelerated evolution of oligodendrocytes in the human brain. Proc. Natl. Acad. Sci. 116, 24334–24342 (2019).

87. S. Zichri-David, L. Shkuri, T. Ast, Pulling back the mitochondria’s iron curtain. Npj Metab. Health Dis. 3, 6 (2025).

88. G. Isaya, Mitochondrial iron-sulfur cluster dysfunction in neurodegenerative disease. Front. Pharmacol. 5, 29 (2014).

89. X. Xu, Q. Wang, M. Zhang, Age, gender, and hemispheric differences in iron deposition in the human brain: An *in vivo* MRI study. NeuroImage 40, 35–42 (2008).

90. S. Treit, et al., R2* and quantitative susceptibility mapping in deep gray matter of 498 healthy controls from 5 to 90 years. Hum. Brain Mapp. 42, 4597–4610 (2021).

91. J. Li, Q. Zhang, Y. Che, N. Zhang, L. Guo, Iron Deposition Characteristics of Deep Gray Matter in Elderly Individuals in the Community Revealed by Quantitative Susceptibility Mapping and Multiple Factor Analysis. Front. Aging Neurosci. 13 (2021).

92. N.-J. Gong, C.-S. Wong, E. S. Hui, C.-C. Chan, L.-M. Leung, Hemisphere, gender and age-related effects on iron deposition in deep gray matter revealed by quantitative susceptibility mapping. NMR Biomed. 28, 1267–1274 (2015).

93. J. Acosta-Cabronero, M. J. Betts, A. Cardenas-Blanco, S. Yang, P. J. Nestor, In Vivo MRI Mapping of Brain Iron Deposition across the Adult Lifespan. J. Neurosci. 36, 364–374 (2016).

94. D. J. Madden, J. L. Merenstein, Quantitative susceptibility mapping of brain iron in healthy aging and cognition. NeuroImage 282, 120401 (2023).

95. N. Persson, et al., Age and Sex Related Differences in Subcortical Brain Iron Concentrations among Healthy Adults. NeuroImage 122, 385–398 (2015).

96. C. E. Finch, Evolution of the human lifespan and diseases of aging: Roles of infection, inflammation, and nutrition. Proc. Natl. Acad. Sci. 107, 1718–1724 (2010).

97. L. J. Lowenstine, R. McManamon, K. A. Terio, Comparative Pathology of Aging Great Apes: Bonobos, Chimpanzees, Gorillas, and Orangutans. Vet. Pathol. 53, 250–276 (2016).

98. M. Yazdkhasti, M. Simbar, F. Abdi, Empowerment and Coping Strategies in Menopause Women: A Review. Iran. Red Crescent Med. J. 17, e18944 (2015).

99. S. S. Dasharathy, et al., Menstrual Bleeding Patterns Among Regularly Menstruating Women. Am. J. Epidemiol. 175, 536–545 (2012).

100. J. M. Plavcan, Sexual dimorphism in primate evolution. Am. J. Phys. Anthropol. 116, 25–53 (2001).

101. C. Birkl, et al., Temperature-induced changes of magnetic resonance relaxation times in the human brain: A postmortem study. Magn. Reson. Med. 71, 1575–1580 (2014).

102. N. Weiskopf, S. Mohammadi, A. Lutti, M. F. Callaghan, Advances in MRI-based computational neuroanatomy: from morphometry to in-vivo histology. Curr. Opin. Neurol. 28, 313 (2015).

103. A. Field, Discovering Statistics Using IBM SPSS Statistics (6th Edition) – ScienceOpen.

104. B. B. Avants, C. L. Epstein, M. Grossman, J. C. Gee, Symmetric diffeomorphic image registration with cross-correlation: evaluating automated labeling of elderly and neurodegenerative brain. Med. Image Anal. 12, 26–41 (2008).

105. M. Brammerloh, et al., In Situ Magnetometry of Iron in Human Dopaminergic Neurons Using Superresolution MRI and Ion-Beam Microscopy. Phys. Rev. X 14, 021041 (2024).

106. S. Vickery, et al., Chimpanzee brain morphometry utilizing standardized MRI preprocessing and macroanatomical annotations. eLife 9, e60136 (2020).

107. M. Zubkov, et al., Pooling quantitative MRI data: A multi-protocol study of healthy subcortical aging. Imaging Neurosci. 4, IMAG.a.1315 (2026).

