## Supplementary Material for "Evolution of Age-Related Brain Iron Accumulation: Exploring a Potential Factor in Human-Specific Vulnerability in Neurodegeneration"

**Supplementary Table 1:**

| Case | Age (y) | Sex | Subspecies | Site | PMI (h) | Cause of death |
|---|---|---|---|---|---|---|
| A | 0.1 | M | schweinfurthii | wild | 4 | con-specific aggression |
| B | 1±1 | M | troglodytes | wild | 4.5 | infanticide |
| C | 1.6 | M | verus | sanctuary | <16 | con-specific aggression |
| D | 1.75 | M | verus | wild | 24 | Bcbva infection |
| E | 2.75 | M | verus | wild | 3.5 | starvation |
| F | 6.3 | F | verus | sanctuary | 5 | unknown |
| G | 12±1 | M | verus | sanctuary | 6 | con-specific aggression |
| H | 13±3 | F | schweinfurthii | wild | 15 | inter-specific aggression |
| I | 15 | M | verus | wild | <12 | Bcbva infection |
| J | 16 | M | verus | wild | <16 | Bcbva infection |
| K | 18±3 | M | troglodytes | wild | 11 | con-specific aggression |
| L | 30±5 | M | schweinfurthii | wild | 12 | inter-specific aggression |
| M | 32 | M | verus | zoo | 6 | urolithiasis |
| N | 40±5 | F | verus | wild | <24 | Chronic renal disease |
| O | 41 | F | verus | zoo | 4 | Weakness, pneumonia |
| P | 43 | F | schweinfurthii | zoo | 1 | unknown |
| Q | 44 | F | mixed | zoo | 1 | Cardiovascular disease |
| R | 45±5 | M | verus | wild | 14.5 | Leopard attack |
| S | 45 | M | unknown | zoo | <24 | Cardiovascular disease |
| T | 47 | F | verus | zoo | 4 | Abdominal tumors |
| U | 52 | M | verus | zoo | <24 | Epileptic episode |
| V | 56±5 | F | verus | wild | 2.5 | Leopard attack |

Tissue information for the post mortem brain samples from 22 chimpanzees (Pan troglodytes). The post mortem interval (PMI) denotes the time span between death and brain fixation.

### Supplementary Figure 1:

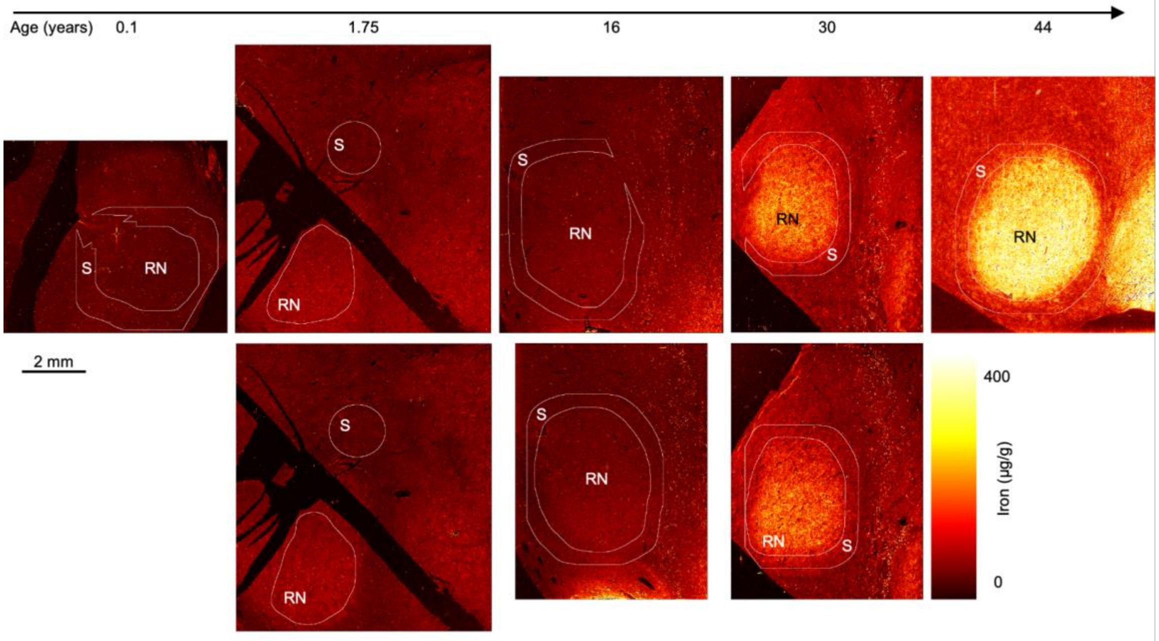


Quantitative iron maps obtained using XRF in post mortem chimpanzee brains of five chimpanzees of different ages showed increasing iron concentrations in the red nucleus (RN) with age. The area S surrounding the RN was used as a reference region to determine the difference in iron concentration in RN and S for the ODR in Fig. 1 to quantify linear relationship between $R2^*$ and tissue iron content. For the cases where two sections were scanned, the mean was taken for the results in Table 1. For the two youngest individuals, cuts in the tissue sections can be seen and accordingly, the area S was manually selected.

### Supplementary Figure 2:

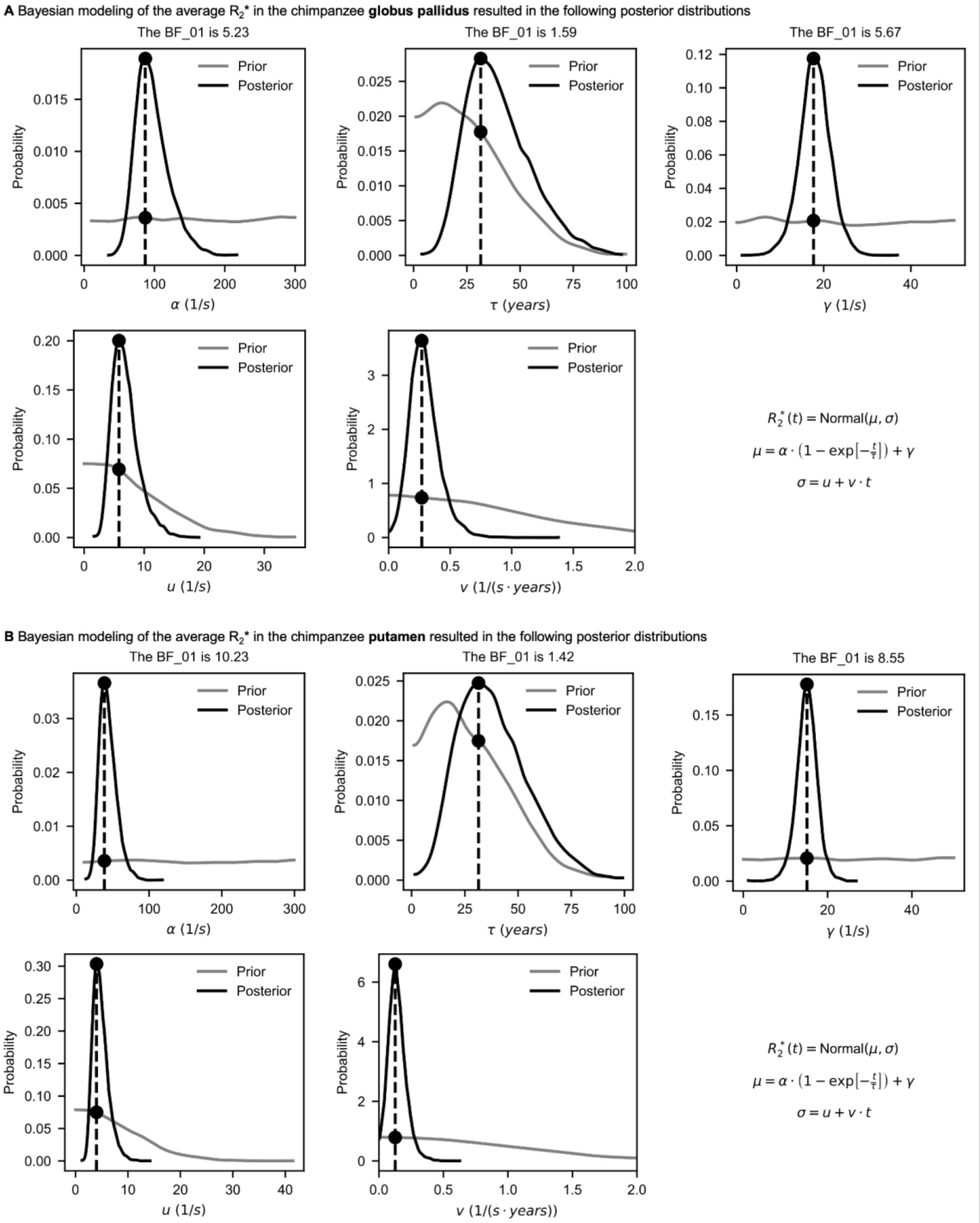



Prior and posterior distributions (probability densities) for the parameters of the Bayesian model of mean $R2^*$ in the **A:** globus pallidus and **B:** putamen. Bayes factors (BF) are indicated for the relevant parameters.

### Supplementary Figure 3:

**A** Bayesian modeling of the average $R_2^*$ in the chimpanzee **thalamus** resulted in the following posterior distributions

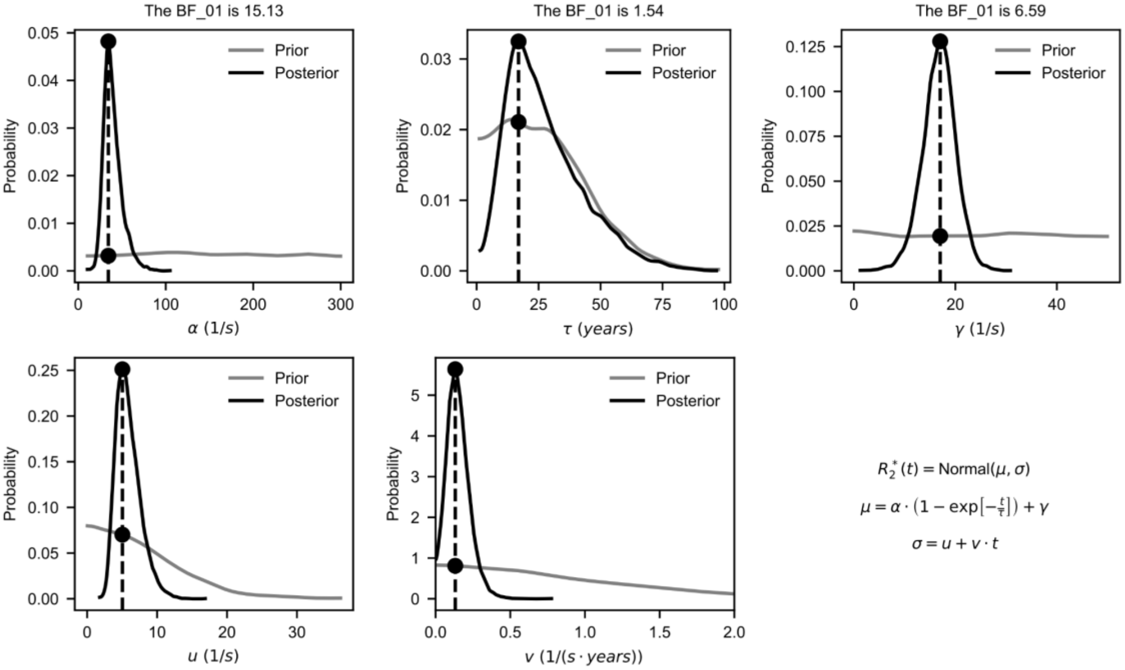



Prior and posterior distributions (probability densities) for the parameters of the Bayesian model of mean R2* in the thalamus of chimpanzees. Bayes factors are indicated for the relevant parameters.

### Supplementary Figure 4:

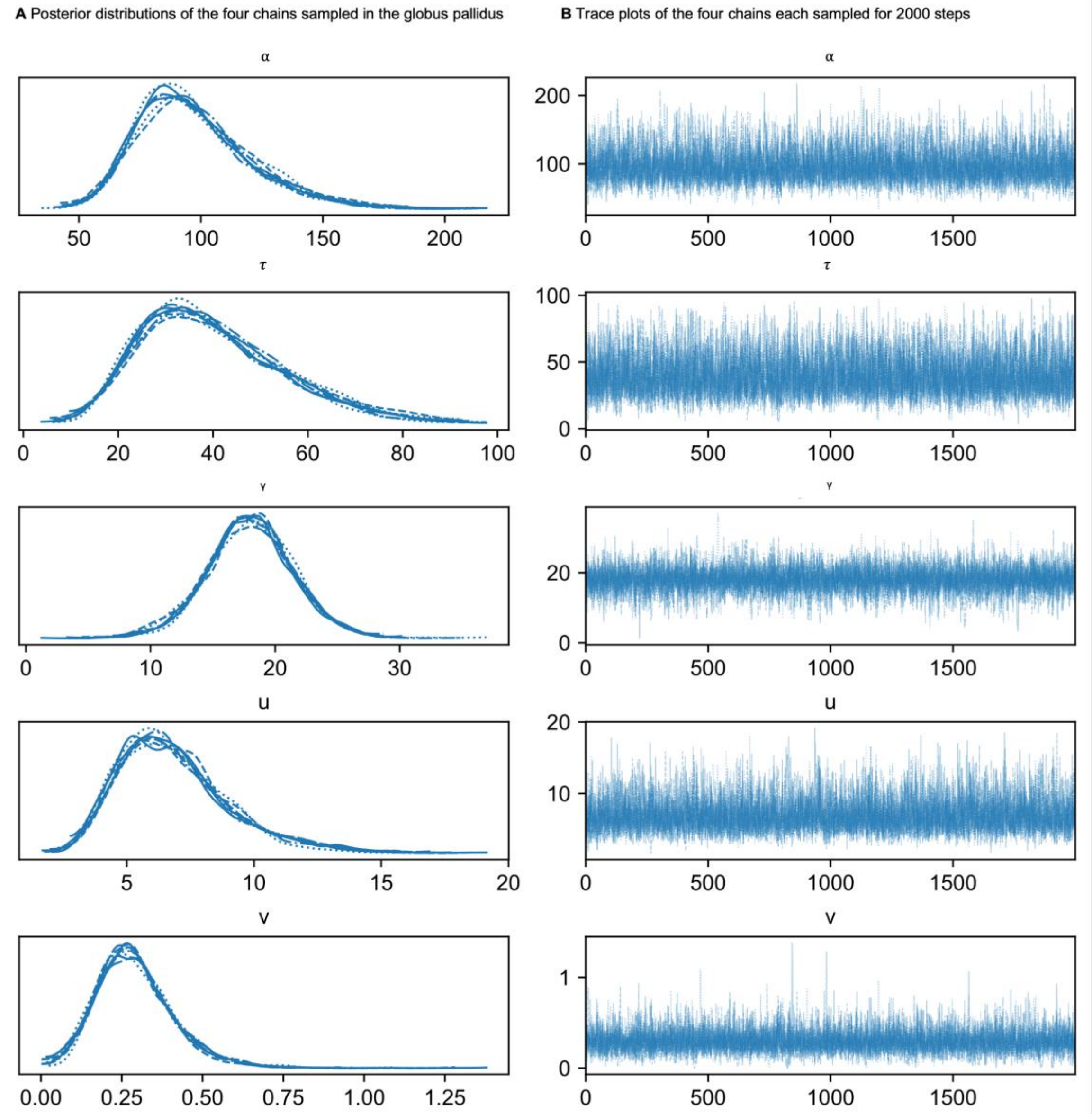


**A:** Posterior distributions of the five parameters for the four different chains sampled by Markov Chain Monte Carlo (MCMC) in the globus pallidus of chimpanzees. **B:** The sampling process of the four chains are shown for quality assurance.

#### Supplementary Figure 5:

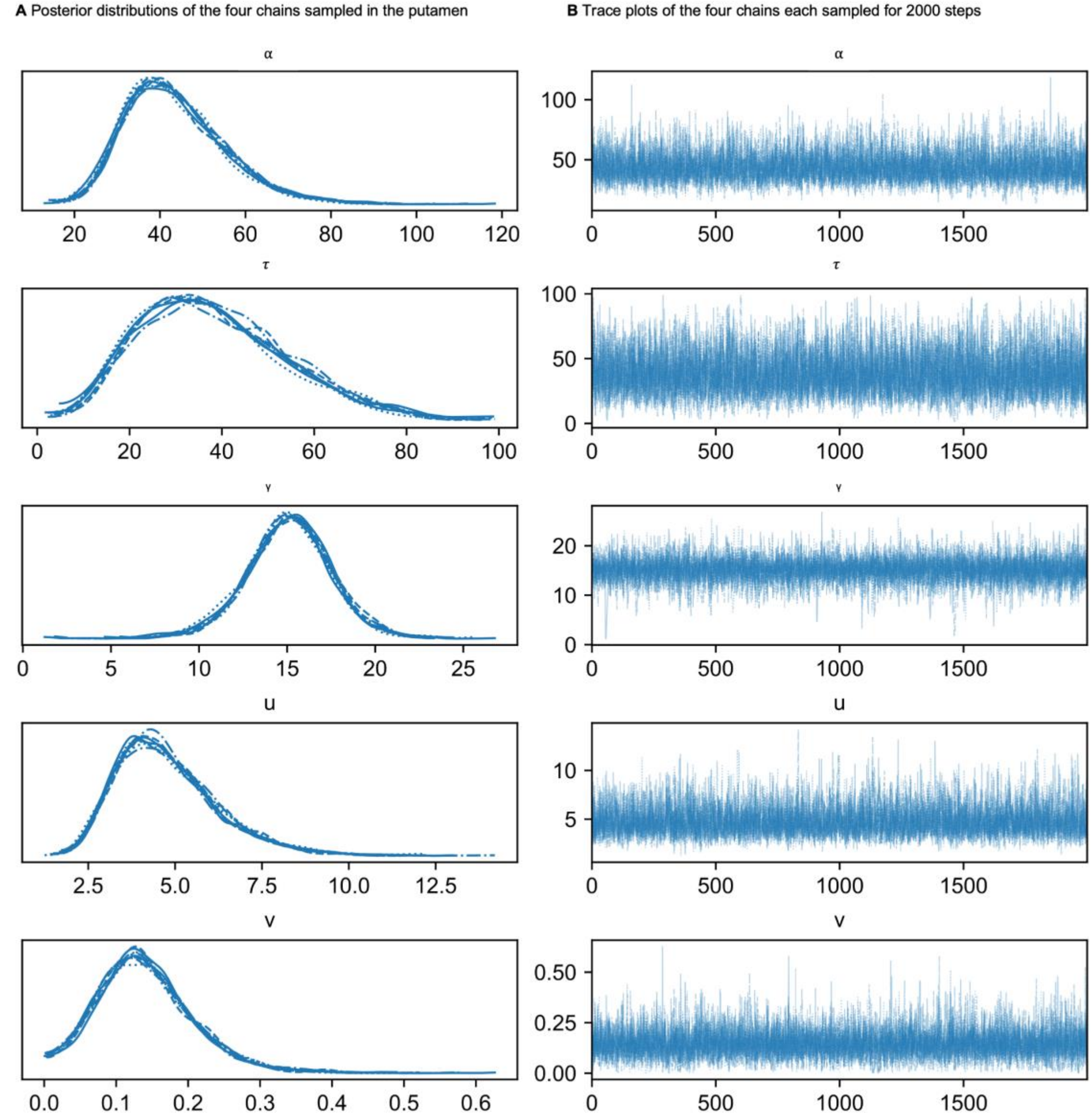


**A:** Posterior distributions of the five parameters for the four different chains sampled by Markov Chain Monte Carlo (MCMC) in the putamen of the chimpanzees. **B:** The sampling process of the four chains are shown for quality assurance.

#### Supplementary Figure 6:

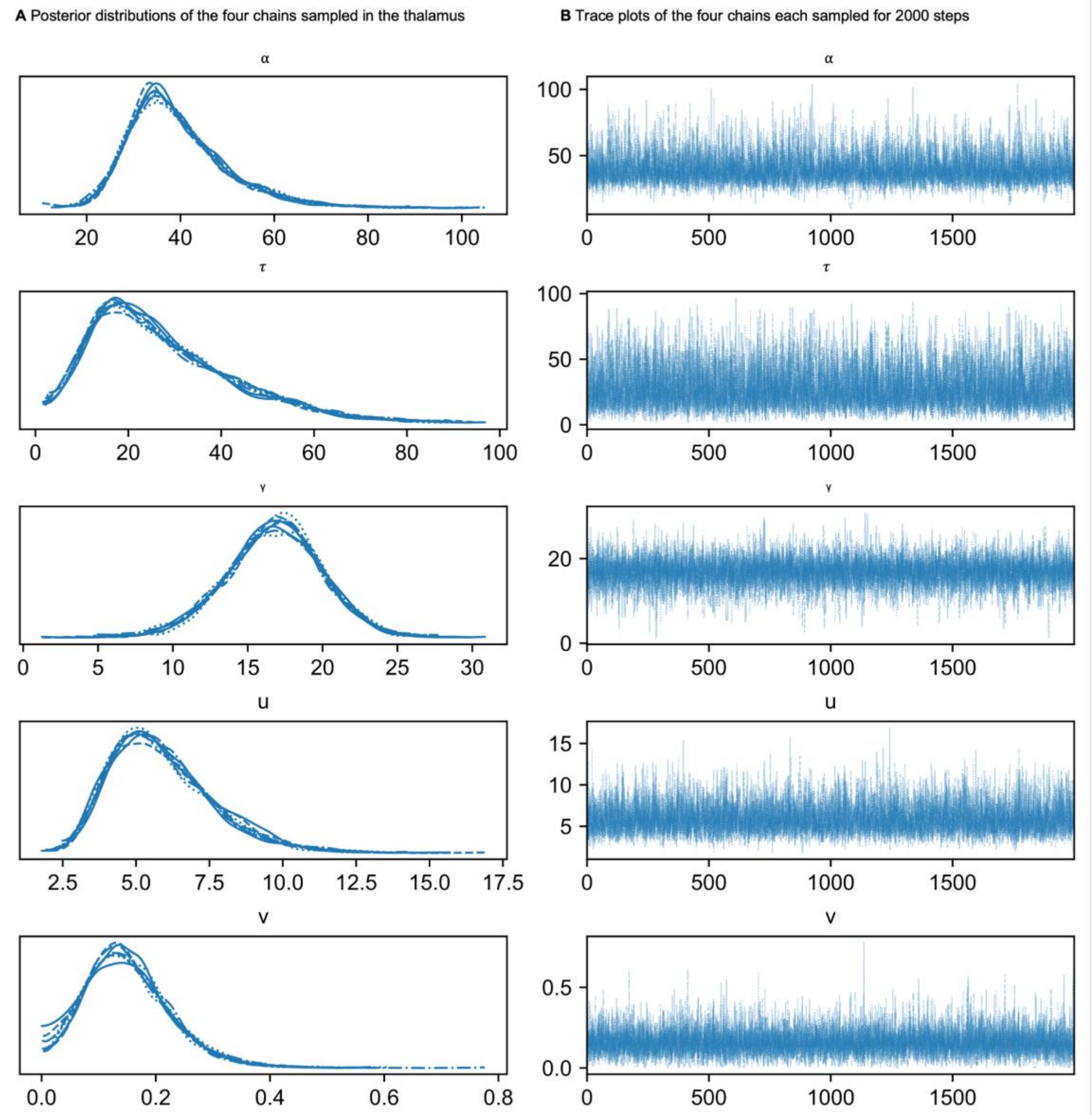



**A:** Posterior distributions of the five parameters for the four different chains sampled by Markov Chain Monte Carlo (MCMC) in the thalamus of the chimpanzees. **B:** The sampling process of the four chains are shown for quality assurance.

#### Supplementary Description 1: ANOVA testing sex differences in subcortical iron in human and chimpanzees.

To investigate sex differences in humans and chimpanzees a multi-factorial analysis of variance (ANOVA) was conducted. For both species, the factors sex, age, and their interaction were tested. In the case of chimpanzees, the analysis also included the factor living environment (captive/wild). These analyses were likewise restricted to adult individuals (>18 y). To verify the assumptions for an ANOVA, which are (1) normally distributed data and (2) homogenous variance across tested groups, a Shapiro-Wilk test (1) and a Levene test (2) were conducted first.

The Shapiro-Wilk test showed that for some regions the assumption of a normal distribution was violated (Supplementary Table 3). Despite these deviations, the ANOVA is considered robust against moderate violations of normality. Moreover, by analyzing the data as aggregated median values for each region, the influence of outliers is mitigated, and the impact of non-normal distributions is minimized, supporting the validity of the analysis. To evaluate the second assumption, the Levene test was conducted to assess the homogeneity of variances. The results demonstrated that variances were consistent across groups in all regions (Supplementary Table 3). These findings, combined with the robustness of the ANOVA to moderate normality violations, support its use as an appropriate analytical method. Nonetheless, careful interpretation is required for regions where significant deviations from normality were observed.

For the human data, the ANOVA revealed no significant effects for any of the three tested factors - age, sex, or their interaction – across all regions (Supplementary Table 3).

In contrast, the ANOVA for the chimpanzee data revealed numerous significant effects (Supplementary Table 3). The factor sex and the factor of interaction of sex and age were highly significant in six regions, with the AMG and SN showing no significant effects. The factors age and living environment independently showed significant effects in five and three regions, respectively.

**Supplementary Table 2:** Shapiro-Wilk test and Levene test performed for the eight regions of interest. If the p-value of the Shapiro-Wilk test is $\geq 0.05$ (bold values) the data are considered as normally distributed, which is the case for two regions. If the p-value of the Levene test is $\geq 0.05$, the variance in the data is considered homogenous, which is the case for seven regions.

| Region | Shapiro-Wilk-Statistic | p-value | Normal distribution? | Levene-Statistic | p-value | equal variance? |
|---|---|---|---|---|---|---|
| Subthalamic nucleus | 0.9073 | 0.0308 | No | 1.4586 | **0.1870** | **Yes** |
| Substantia nigra | 0.9313 | **0.1044** | **Yes** | 2.5636 | 0.0150 | No |
| Red Nucleus | 0.8792 | 0.0080 | No | 1.2499 | **0.2906** | **Yes** |
| Globus pallidus pars interna | 0.9006 | 0.0221 | No | 1.1834 | **0.3321** | **Yes** |
| Globus pallidus pars externa | 0.9470 | **0.2335** | **Yes** | 1.1733 | **0.3388** | **Yes** |
| Thalamus | 0.7942 | 0.002 | No | 0.7182 | **0.7239** | **Yes** |
| Amygdala | 0.7749 | 0.001 | No | 1.0013 | **0.4679** | **Yes** |
| Striatum | 0.8678 | 0.0048 | No | 1.0934 | **0.3953** | **Yes** |

**Supplementary Table 3:** Results of the Bonferroni-Holm-corrected ANOVA, testing if the factors sex, age, the interaction of sex and age (and the living environment) have significant influence on adult brain iron levels. In humans, the ANOVA did not reveal any significant factors. In chimpanzees, significant factors are highlighted with a blue background, and p-values are displayed in bold.

| | | Humans | | | Chimpanzees | | |
|---|---|---|---|---|---|---|---|
| **Region** | **Factor** | **df** | **F-Statistic** | **p-value** | **df** | **F-Statistic** | **p-value** |
| Subthalamic nucleus | C(Sex) | 1 | 0.090 | 0.766 | 1 | 12.3785 | **0.0023*** |
| | C(Wild_Captive) | | | | 1 | 0.7713 | 0.3908 |
| | Age | 1 | 1.285 | 0.265 | 1 | 7.7066 | 0.0120 |
| | C(Sex):Age | 1 | 0.226 | 0.638 | 1 | 10.7457 | **0.0040*** |
| | Residual | 34 | | | 19 | | |
| Substantia nigra | C(Sex) | 1 | 0.071 | 0.791 | 1 | 3.9417 | 0.0617 |
| | C(Wild_Captive) | | | | 1 | 0.4122 | 0.5285 |
| | Age | 1 | 0.481 | 0.493 | 1 | 1.3337 | 0.2625 |
| | C(Sex):Age | 1 | 0.156 | 0.695 | 1 | 3.1023 | 0.0943 |
| | Residual | 34 | | | 19 | | |
| Red Nucleus | C(Sex) | 1 | 1.140 | 0.293 | 1 | 45.7849 | **0.000002***** |
| | C(Wild_Captive) | | | | 1 | 6.8152 | 0.017191 |
| | Age | 1 | 0.933 | 0.341 | 1 | 32.9253 | **0.000016***** |
| | C(Sex):Age | 1 | 2.051 | 0.161 | 1 | 32.5036 | **0.000017***** |
| | Residual | 34 | | | 19 | | |
| Globus pallidus pars interna | C(Sex) | 1 | 0.006 | 0.940 | 1 | 10.0288 | **0.0051*** |
| | C(Wild_Captive) | | | | 1 | 6.0136 | 0.0240 |
| | Age | 1 | 0.104 | 0.749 | 1 | 6.3540 | 0.0208 |
| | C(Sex):Age | 1 | 0.052 | 0.820 | 1 | 7.1843 | 0.0150 |
| | Residual | 34 | | | 19 | | |
| Globus pallidus pars externa | C(Sex) | 1 | 0.005 | 0.945 | 1 | 26.9525 | **0.00005***** |
| | C(Wild_Captive) | | | | 1 | 7.7071 | 0.0120 |
| | Age | 1 | 1.923 | 0.175 | 1 | 15.7608 | **0.0008**** |
| | C(Sex):Age | 1 | 0.041 | 0.842 | 1 | 19.1550 | **0.0003**** |
| | Residual | 34 | | | 19 | | |
| Thalamus | C(Sex) | 1 | 0.045 | 0.834 | 1 | 10.2830 | **0.0046*** |
| | C(Wild_Captive) | | | | 1 | 0.2896 | 0.5967 |

| | | | | | | | |
| --- | --- | --- | --- | --- | --- | --- | --- |
| | Age | 1 | 0.161 | 0.691 | 1 | 5.8981 | 0.0253 |
| | C(Sex):Age | 1 | 0.001 | 0.971 | 1 | 8.8853 | 0.0077 |
| | Residual | 34 | | | 19 | | |
| Amygdala | C(Sex) | 1 | 0.001 | 0.980 | 1 | 4.7240 | 0.0426 |
| | C(Wild_Captive) | | | | 1 | 0.3306 | 0.5720 |
| | Age | 1 | 0.098 | 0.757 | 1 | 2.9166 | 0.1040 |
| | C(Sex):Age | 1 | 0.001 | 0.973 | 1 | 4.1821 | 0.0550 |
| | Residual | 34 | | | 19 | | |
| Striatum | C(Sex) | 1 | 0.213 | 0.647 | 1 | 9.4758 | **0.0062*** |
| | C(Wild_Captive) | | | | 1 | 0.0258 | 0.8740 |
| | Age | 1 | 3.505 | 0.070 | 1 | 4.0950 | 0.0573 |
| | C(Sex):Age | 1 | 0.126 | 0.725 | 1 | 8.1871 | 0.0100 |
| | Residual | 34 | | | 19 | | |

**Supplementary Table 4: Post hoc joint ANOVA including GPE, RN, GPI, STN, STR and THA for humans and chimpanzees.** Computation of classical and Bayesian ANOVA performed in JASP 0.95.1.

***Classical ANOVA***

| Cases | Sum of Squares | df | Mean Square | F | p |
|---|---|---|---|---|---|
| Species | 1,093.8 | 1 | 1,093.79 | 22.584 | < .001 |
| Sex | 531.5 | 1 | 531.45 | 10.973 | .001 |
| Roi | 56,388.5 | 5 | 11,277.70 | 232.851 | < .001 |
| Age | 10,701.5 | 27 | 396.35 | 8.184 | < .001 |
| Species*sex | 656.8 | 1 | 656.80 | 13.561 | < .001 |
| Species*roi | 2,032.1 | 5 | 406.42 | 8.391 | < .001 |
| Sex * roi | 1,073.6 | 5 | 214.73 | 4.433 | < .001 |
| Species*sex*roi | 1,362.5 | 5 | 272.51 | 5.627 | < .001 |
| Residuals | 12,059.8 | 249 | 48.43 | | |

*Note.* Type III Sum of Squares

***Bayesian ANOVA: Model Comparison***

| Models | P(M) | P(M\|data) | $BF_M$ | $BF_{10}$ | error % |
|---|---|---|---|---|---|
| Species*sex + species*roi + species* sex* roi | 0.200 | 0.976 | 163.359 | 1.000 | |
| Species*sex + species*roi | 0.200 | 0.024 | 0.098 | 0.024 | 8.207 |
| Species*roi | 0.200 | $7.053×10^{-6}$ | $2.821×10^{-5}$ | $7.226×10^{-6}$ | 8.037 |
| Species*sex | 0.200 | $1.146×10^{-6}$ | $4.583×10^{-6}$ | $1.174×10^{-6}$ | 8.367 |
| Null model (incl. species, sex, age, roi, sex*roi) | 0.200 | $6.556×10^{-10}$ | $2.622×10^{-9}$ | $6.716×10^{-10}$ | 5.737 |

*Note.* All models include species, sex, age, roi, sex*roi.

### Supplementary Figure 7:

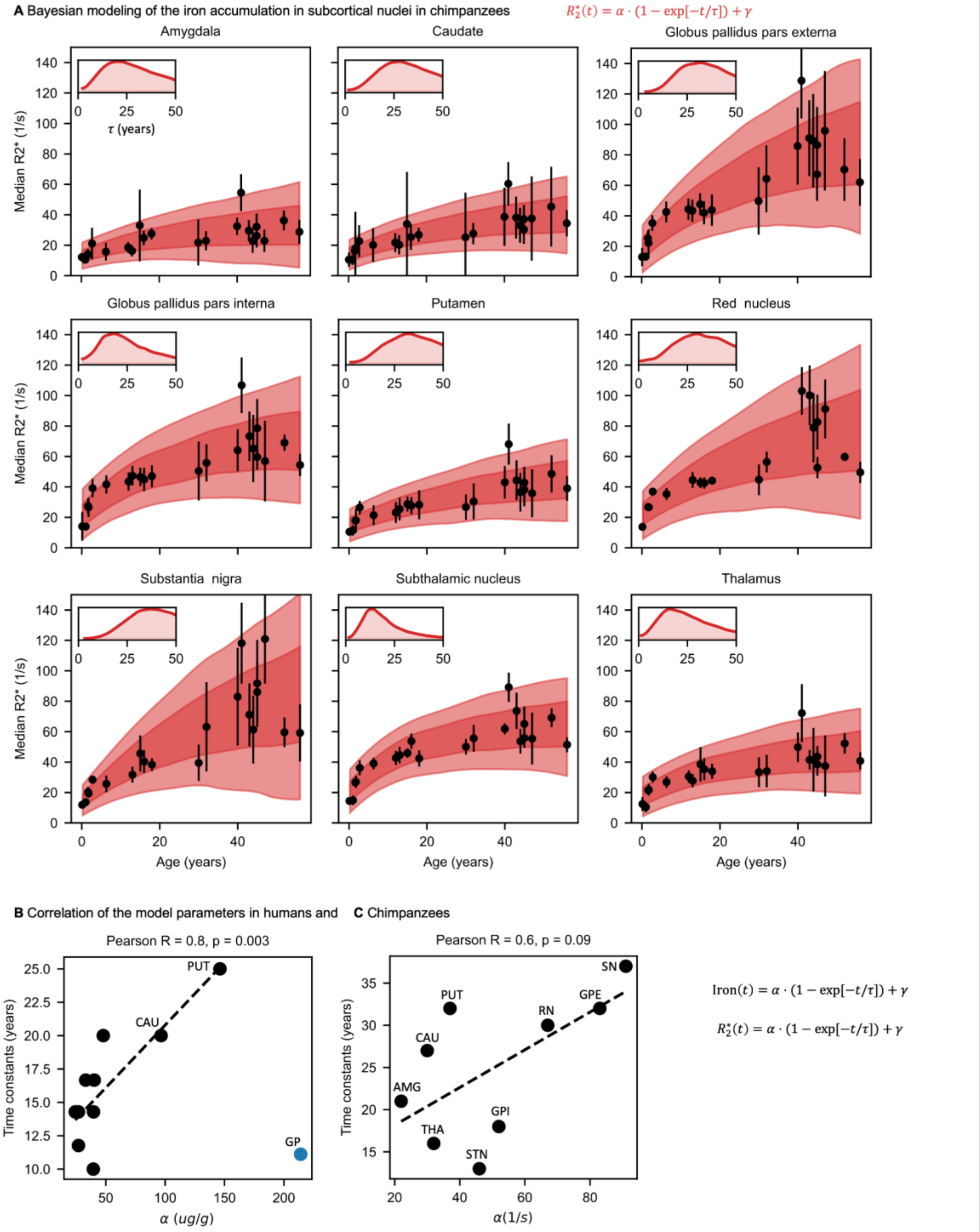


**Lifespan trajectories of median R2* in different subcortical regions of chimpanzees. A:** Age-dependence of subcortical iron levels in chimpanzees. Each data point presents the mean of median R2* determined in the segmentation of the respective subcortical region in each hemisphere, the error bars show the standard deviation of R2* in the region for each individual. Bayesian modeling using an exponential saturation model resulted in the posterior distribution of the characteristic time constants for iron accumulation (inset). 10% and 68% HDI are shown as shaded areas. Maximum of the posterior distribution for the time constant are: amygdala (AMG) 21 y, caudate (CAU) 27 y, globus pallidus pars externa (GPE) 32 y, globus pallidus pars interna (GPI) 18 y, red nucleus (RN) 32 y, substantia nigra (SN) 37 y, putamen (PUT) 13 y, thalamus (THA) 16 y. **B:** A positive correlation between the time constants $\tau$ and the scaling factor $\alpha$ was observed in the fitted parameters in humans when omitting the GP (unlabeled data points are cortical brain regions) (11). **C:** Similarly, $\tau$ and $\alpha$ show a positive correlation in the chimpanzee data, including the GP. No significant correlation was found between the time constant and level at birth ɣ.

**Supplementary Table 5: Comparison of manual and automatic segmentation of RN and SN**
The SN and RN were segmented manually, because automatic segmentation was imprecise. The DICE coefficients of both segmentations are compared below. For the RN, the average Dice coefficient across all subjects was 0.615. For the SN, the Dice coefficient on average of 0.388. Only three subjects achieved coefficients above 0.6. Most subjects had coefficients ranging between 0.4 and 0.6. As a result, the manually created masks for both the RN and SN were used instead of the automatically segmented masks for all subsequent analyses. Case B was excluded for RN due to limited contrast; case G was excluded due to missing midbrain. Three chimpanzees (Case I, J and N) showed results $< 0.1$ for the SN, caused by damaged brain tissue or limited contrast.

| Case | Dice left RN | Dice right RN | Dice total RN | Dice left SN | Dice right SN | Dice total SN |
|---|---|---|---|---|---|---|
| A | 0.395 | 0.583 | 0.495 | 0.001 | 0.439 | 0.189 |
| B | - | - | - | 0.122 | 0.000 | 0.083 |
| C | 0.592 | 0.690 | 0.639 | 0.627 | 0.610 | 0.619 |
| D | 0.649 | 0.673 | 0.660 | 0.453 | 0.664 | 0.571 |
| E | 0.549 | 0.571 | 0.559 | 0.513 | 0.632 | 0.571 |
| F | 0.741 | 0.744 | 0.742 | 0.429 | 0.458 | 0.444 |
| G | - | - | - | - | - | - |
| H | 0.613 | 0.745 | 0.676 | 0.473 | 0.522 | 0.497 |
| I | 0.401 | 0.075 | 0.302 | 0.000 | 0.000 | 0.000 |
| J | 0.451 | 0.403 | 0.427 | 0.058 | 0.000 | 0.033 |
| K | 0.477 | 0.502 | 0.488 | 0.121 | 0.531 | 0.290 |
| L | 0.638 | 0.781 | 0.711 | 0.492 | 0.248 | 0.371 |
| M | 0.643 | 0.550 | 0.595 | 0.409 | 0.521 | 0.466 |
| N | 0.317 | 0.272 | 0.292 | 0.117 | 0.056 | 0.085 |
| O | 0.734 | 0.735 | 0.735 | 0.681 | 0.658 | 0.670 |
| P | 0.892 | 0.825 | 0.857 | 0.404 | 0.284 | 0.351 |
| Q | 0.777 | 0.688 | 0.727 | 0.663 | 0.541 | 0.605 |
| R | 0.645 | 0.715 | 0.684 | 0.264 | 0.497 | 0.381 |
| S | 0.799 | 0.720 | 0.756 | 0.566 | 0.641 | 0.597 |
| T | 0.785 | 0.736 | 0.759 | 0.515 | 0.624 | 0.570 |
| U | 0.418 | 0.444 | 0.431 | 0.217 | 0.293 | 0.253 |
| V | 0.773 | 0.741 | 0.756 | 0.482 | 0.508 | 0.494 |
